# Predictable perturbations have good neighbors

**DOI:** 10.64898/2026.12.19.775237

**Authors:** Samuel Presman, Brett C. Jones, John Platig

**Affiliations:** Department of Genome Sciences, University of Virginia; Department of Biomedical Engineering, University of Virginia

## Abstract

A central goal of systems biology is to predict the downstream effects of activating or inactivating a gene. High-throughput assays now make it possible to perturb many genes in parallel and measure the corresponding transcriptomic response. Because these assays are costly and the downstream effects of altering a gene are condition-specific, efforts are underway to build “virtual cell” models. Many leading models combine prior biological knowledge with Perturb-seq screens to predict unseen perturbations. However, the extent to which these models’ performance tracks agreement between prior knowledge and perturbation data has received little attention. To quantify this, we use neighborhood alignment, a model-free, per-perturbation measure of how well a perturbation’s neighbors in a prior-knowledge embedding match its neighbors in the Perturb-seq data. Model performance was strongly correlated with neighborhood alignment across 13 datasets and all models tested. Dataset-level performance was disproportionately driven by the best-aligned perturbations, which were enriched for established biological processes. Inspired by neighborhood alignment, we tested Nadaraya–Watson kernel regression, a one-parameter model that weights training perturbations by their similarity in the prior-knowledge embedding. It matched or outperformed five other architectures on all 13 datasets. We therefore propose Nadaraya–Watson kernel regression as a baseline for future models and neighborhood alignment as an inexpensive tool for matching knowledge sources and perturbations.

## Introduction

Identifying the causal impacts of a genetic perturbation on the transcriptomic response of the cell is a key challenge in computational and systems biology. Recent advances in genome-wide Perturb-seq [1, 2] and related technologies [2–4] enable modulating every gene in the genome and measuring the resulting transcriptomic response. However, a single genome-wide screen covers one cell type in one condition and needs about 20,000 perturbations [3], making exhaustively mapping conditions across many cell types experimentally infeasible. To address this challenge, deep learning approaches trained on perturbation data have been proposed to predict the transcriptomic response to an unseen perturbation. Successful models could prioritize new perturbations to test, identify drug targets, and generate regulatory hypotheses.

Despite promising early successes [5, 6], deep learning models have encountered challenges. Much of the performance of early models could be attributed to predicting the mean transcriptomic response, resulting in linear models matching or outperforming these computationally expensive deep learning approaches [7]. This is due, in part, to common cellular responses (e.g., cell-cycle phase, ribosome biogenesis) overwhelming perturbation-specific effects [8]. These processes, while typically not of interest, can generate large gene expression responses that are rewarded by standard metrics. Recent work [8–10] has proposed custom metrics to adjust for these global responses and better capture perturbation-specific effects.

In addition to refining evaluation metrics, there is a growing interest in the role that prior-knowledge sources play in perturbation prediction models [5,11,12]. These knowledge sources are typically derived from databases that provide a measure of gene–gene similarity [13–16]. Critically, these gene–gene relationships relate an unseen perturbation to the perturbations in the training data. Recent work [12] has benchmarked many commonly used prior-knowledge sources to propose useful inputs for perturbation prediction. However, it remains unclear which characteristics make prior knowledge useful for the task. We therefore wanted to investigate two things: (1) the similarity in structure between prior-knowledge sources and perturbation response data, and (2) how this similarity correlates with model performance on unseen perturbations.

We introduce neighborhood alignment, a measure we adapted from the dimensionality reduction literature [17, 18], to compute similarity between a perturbation’s neighborhood in the prior-knowledge sources (e.g., other genes in the same protein complex) and its neighborhood in the perturbation screen (e.g., perturbations with similar responses). We found that, overwhelmingly, model performance on an unseen perturbation rises with its neighborhood alignment between the knowledge source and response spaces. All models we tested consistently failed on perturbations with low alignment. Across models and screens, we found that perturbations with high alignment disproportionately contributed to models’ aggregate scores and clustered into coherent processes. In contrast, perturbations with low alignment contributed little or harmed aggregate model performance. We showed that neighborhood alignment ranks embeddings by usefulness for perturbation prediction on a widely used screen without training a model. Inspired by these results, we found that Nadaraya–Watson kernel regression (NWKR) [19, 20], a single-parameter baseline incapable of learning transformations, ties or beats all other models tested on the 13 Perturb-seq screens. We propose this model as a simple baseline for virtual cell models.

## Results

To probe the relationship between prior knowledge and model performance, we collected 13 Perturb-seq screens spanning 102 to 8,514 perturbations across immortalized cell lines and primary CD4^+^ T cells (Methods § 1). In the main figures, we highlighted four widely used screens (K562 Replogle Essential and K562 Replogle GWPS [1], CD4^+^ T cell Zhu [2], HepG2 Nadig [21]) which differ in size, cell type, and lab of origin. We trained four models of varying complexity on these screens: ridge regression, an encoder-only transformer (Fusion) [12], a conditional flow-matching model with a diffusion transformer (DiT) backbone [12, 22], and an attention-based model designed for perturbation prediction (PRESAGE) [11] (Methods § 6).

For each model and screen, we used 40 prior-knowledge embeddings released with PRESAGE [11]. The embedding sources capture diverse biological knowledge, including MSigDB collections [14], STRING protein–protein interactions [15], DepMap functional gene effects [16], image profiles from optical pooled screens [23, 24], text embeddings [25, 26], and protein language model embeddings [27]. All models received the same 40 sources for consistency.

To evaluate model performance, we focused on directional similarity between predicted and observed perturbation response vectors. Because many responses share a common mean component, directional metrics reward a trivial prediction of the mean response [8]. To adjust for this effect, we projected out the training mean from both the predicted and observed responses before scoring (Methods § 5). We call this metric the mean-projected cosine similarity (MPCS). MPCS values near 1 are assigned to predictions that agree with perturbation-specific directions in the response data, values near 0 are assigned to predictions that fail to capture those directions, and negative values stem from predictions that point away from the observed response.

Direction also defines which perturbations are similar to each other. Each perturbation *p* has an embedding vector **e**_*p*_ ∈ ℝ^*D*^ in the embedding (i.e., knowledge source) space E and a response vector **y**_*p*_ ∈ ℝ^*G*^ in the response space Y, where *D* is the number of embedding dimensions and *G* is the number of measured genes (Figure 1). Perturbations whose embedding vectors point in directions similar to **e**_*p*_ are similar to *p* in the embedding (e.g., similar relationships in a GO pathway). Perturbations whose response vectors point in directions similar to **y**_*p*_ have transcriptomic responses similar to *p*’s. The “neighborhoods” 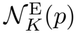 and 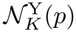 are the sets of the *K* perturbations closest in direction to *p* in the embedding space and response space, respectively.

**Figure 1:**
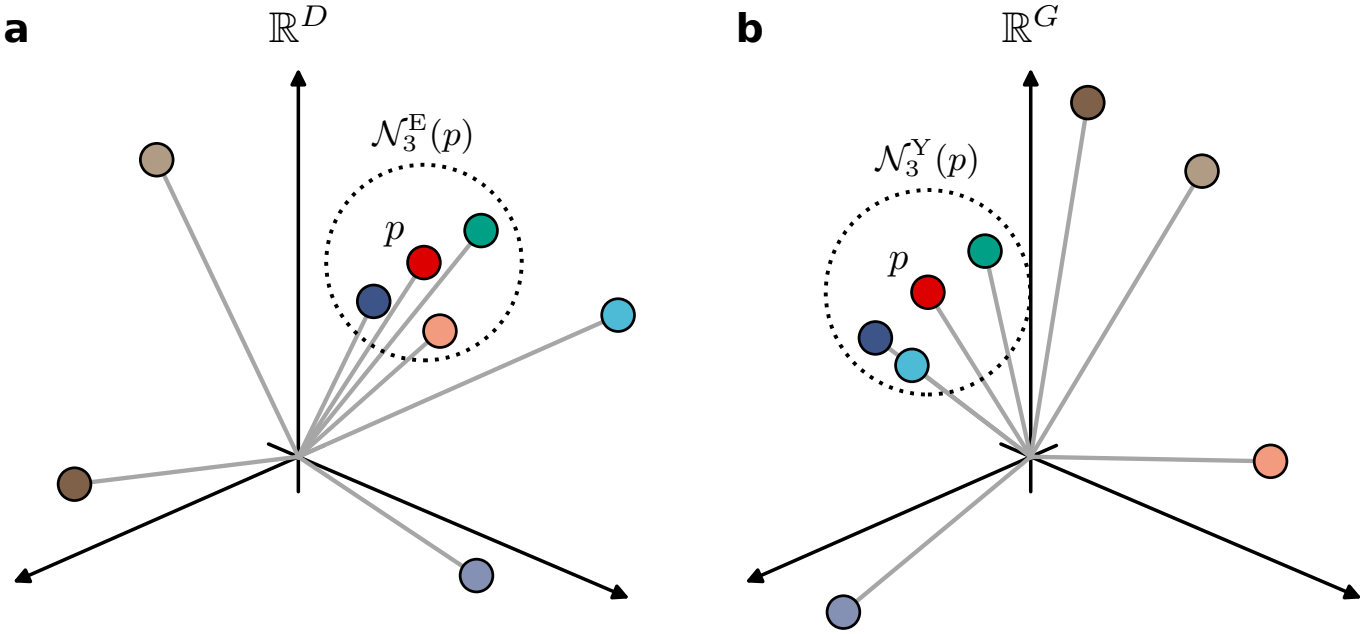
Alignment (AUC_ln *K*_) matches neighborhoods in different spaces. Each perturbation gene can be represented as a vector in the two spaces. In the prior-knowledge embedding space **(a)**, this vector captures the information of the prior knowledge using *D* dimensions. Genes whose vectors point in similar directions have similar information from the prior knowledge (e.g., two genes annotated to the same pathway). In the gene expression response space **(b)**, a perturbation gene is represented by a *G*-dimensional vector where each element represents the change in expression of each response gene post-perturbation. The dotted circle shows the three nearest neighbors (*K* = 3) of *p*, the red perturbation in each space. Perturbation *p*’s neighborhood in the two spaces depends on the geometry of those spaces; here they share two of three neighbors (navy and green). The positions are illustrative.

The four models tested in this work learn maps between these two spaces. These maps are learned on a training set of perturbations and responses and are then applied to predict responses to unseen perturbations. When a perturbation’s embedding neighbors respond similarly, the map can use the embedding nearly as given. When they respond differently, the map must transform the embedding. These models are capable of transformations ranging from linear shearing to complex, non-linear warping of the embedding space. We quantify how much transformation a perturbation requires for a good prediction and ask how model performance varies with it.

To do so, we adapt Lee et al.’s [18] AUC_ln *K*_ measure, originally introduced for multiscale assessment of dimensionality reduction, and use it to compare the similarity of neighborhoods in our two spaces: 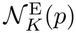 in embedding space (Figure 1a) and 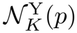 in response space (Figure 1b). Following Lee et al., we weight smaller *K*s more than larger *K*s (Methods § 4). Throughout the paper, we refer to a perturbation’s AUC_ln *K*_ as its alignment. A perturbation with an alignment near 1 has very similar neighborhoods in both spaces and therefore requires little transformation, while alignments near 0 indicate no more overlap than chance, marking a perturbation that requires more transformation.

### Neighborhood alignment reveals predictable perturbations across model architectures

To assess the relationship between alignment and model performance, we plot performance stratified by alignment for each perturbation in a screen (Methods § 8.1). All tested models, regardless of complexity, exhibited the same phenomenon: on average, perturbations that were more aligned were successfully predicted and perturbations that were less aligned were not (Figure 2, top; Figure S1, top). The MPCS rises from −0.01 in the lowest AUC_ln *K*_ decile to 0.40 in the highest decile, averaged over all 13 screens and all four models. The same pattern holds when performance is measured by weighted Pearson correlation [28] in place of MPCS (Figure S2; Methods § 5). Despite being capable of transformations, models broadly could not predict perturbations with low alignment (Table S1).

**Figure 2:**
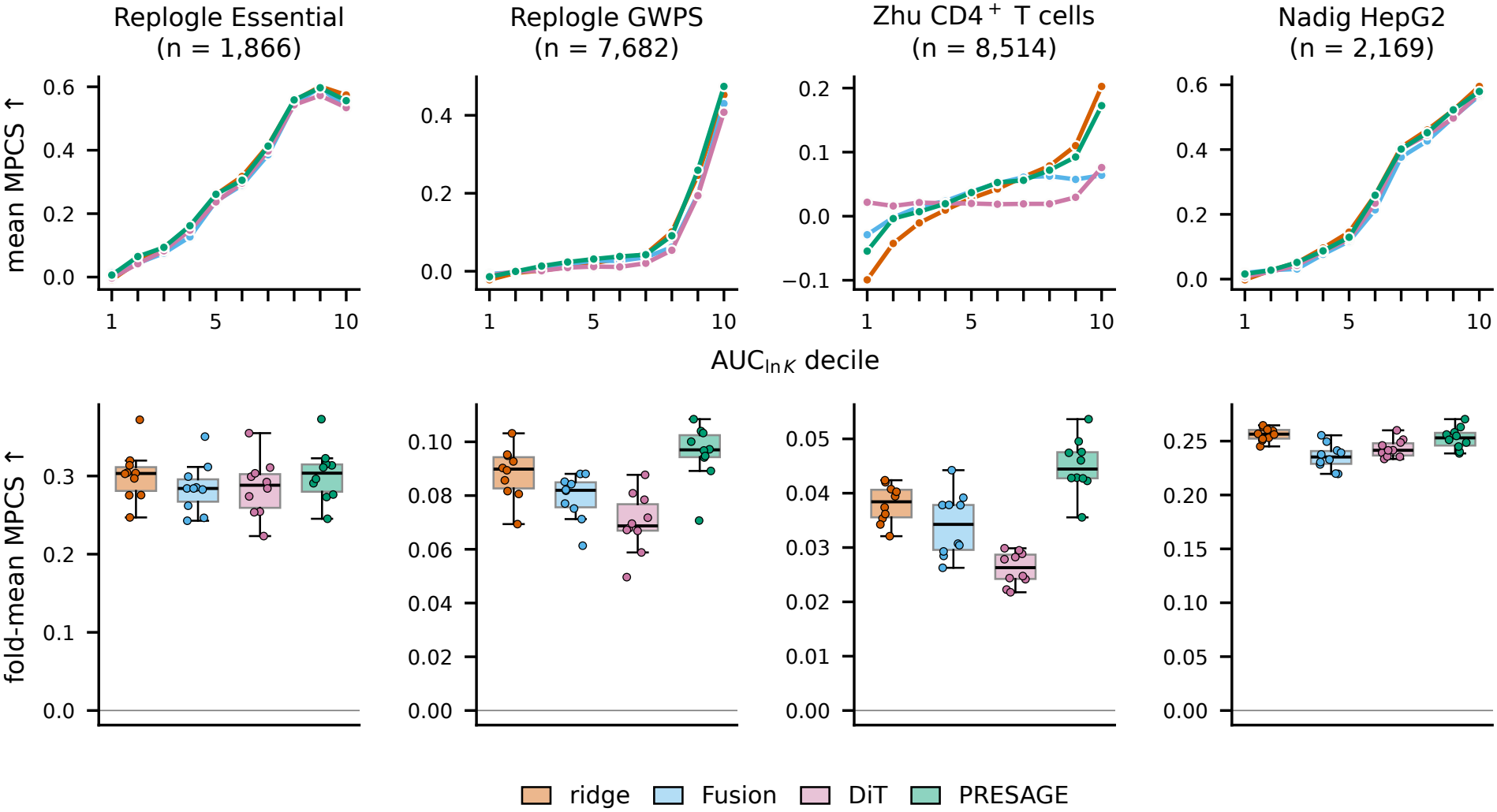
Top: Model performance tracks alignment. Over four perturbation screens, the x-axes bin perturbations into deciles by their alignment between embedding and response space as measured by AUC_ln *K*_. Over four models, the y-axes show the mean of each bin’s MPCS between predicted and actual responses. **Bottom: Aggregate model performance**. Each point is the mean MPCS over the perturbations of one of the ten cross-validation folds (including all AUC_ln *K*_ deciles).

The Spearman correlation *ρ* between per-perturbation alignment and per-perturbation model performance ranges from 0.10–0.83 across screens and models, with median *ρ*=0.60 (Table 1). The ridge tracks alignment most closely (median *ρ*=0.72). The other three models have medians of *ρ*=0.45–0.58. The exceptions are 3 combinations with *ρ <* 0.2: Fusion on Norman, and DiT on Zhu CD4^+^ T cells and Jiang HT29 (*ρ*=0.10–0.15). These combinations have poor model performance across all alignment deciles, deflating *ρ*. Although the top deciles are generally well predicted, the bottom deciles score below 0 in 62% of the tested combinations (32 of the 52 dataset and model combinations), with the ridge scoring −0.10 on Zhu in the lowest decile (Table S1). Interestingly, the ridge has the lowest bottom decile in 12 of the 13 screens, suggesting that the linear model extrapolates in the wrong direction while the others regress towards zero. The strength of the relationship between alignment and performance raises the possibility that perturbations with low alignment share some trivial property, such as worse reproducibility (e.g., poorly aligned perturbations are noisier than their counterparts). We test this by correlating model performance and alignment conditioned on four covariates plausibly driving the relationship: reproducibility, effect size, cell count, and embedding coverage (Methods § 8.2).

**Table 1:**
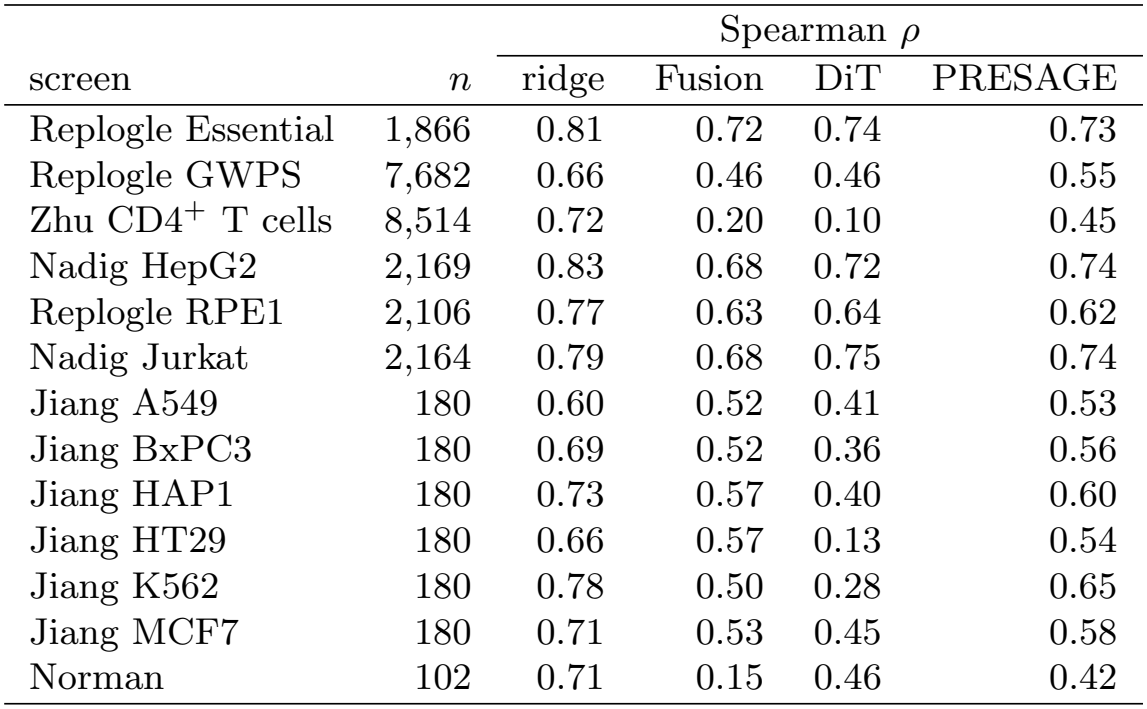
Alignment tracks models’ per-perturbation performance across Perturb-seq screens. The Spearman correlation between a perturbation’s alignment (AUC_ln *K*_) and model performance (MPCS) across all perturbations in a screen. Each perturbation is scored once when its fold is held out. *n*: the screen’s perturbations. The four screens of Figure 2 are shown first.

Of the four tested covariates, reproducibility had the largest effect, lowering *ρ* most on 8–9 of the 13 screens, depending on the model (Tables S2–S5). Controlling for reproducibility lowered *ρ* by a median of 0.02 (at most 0.10, on Nadig HepG2) for ridge, the model with the strongest *ρ*, and by a median of 0.06 (at most 0.16, on Nadig HepG2) for DiT, the model with the weakest. Controlling for all four covariates lowered *ρ* by a median of 0.03–0.08 and by at most 0.18 (Fusion on Nadig HepG2). These covariates therefore do not explain most of the raw correlation.

### Most of a model’s performance is carried by well-aligned perturbations

Benchmarks of virtual cell models typically report aggregate scores [12, 29]. Given the consistently weak performance of models on poorly aligned perturbations, we asked how much each alignment decile contributes to the aggregate score. To calculate this contribution, we normalized the total per-perturbation performance of each decile and called the result the decile’s “share” (Figure 3, line graph; Figure S3; Methods § 8.3). A share of 10% across all deciles would imply that alignment does not meaningfully stratify performance.

**Figure 3:**
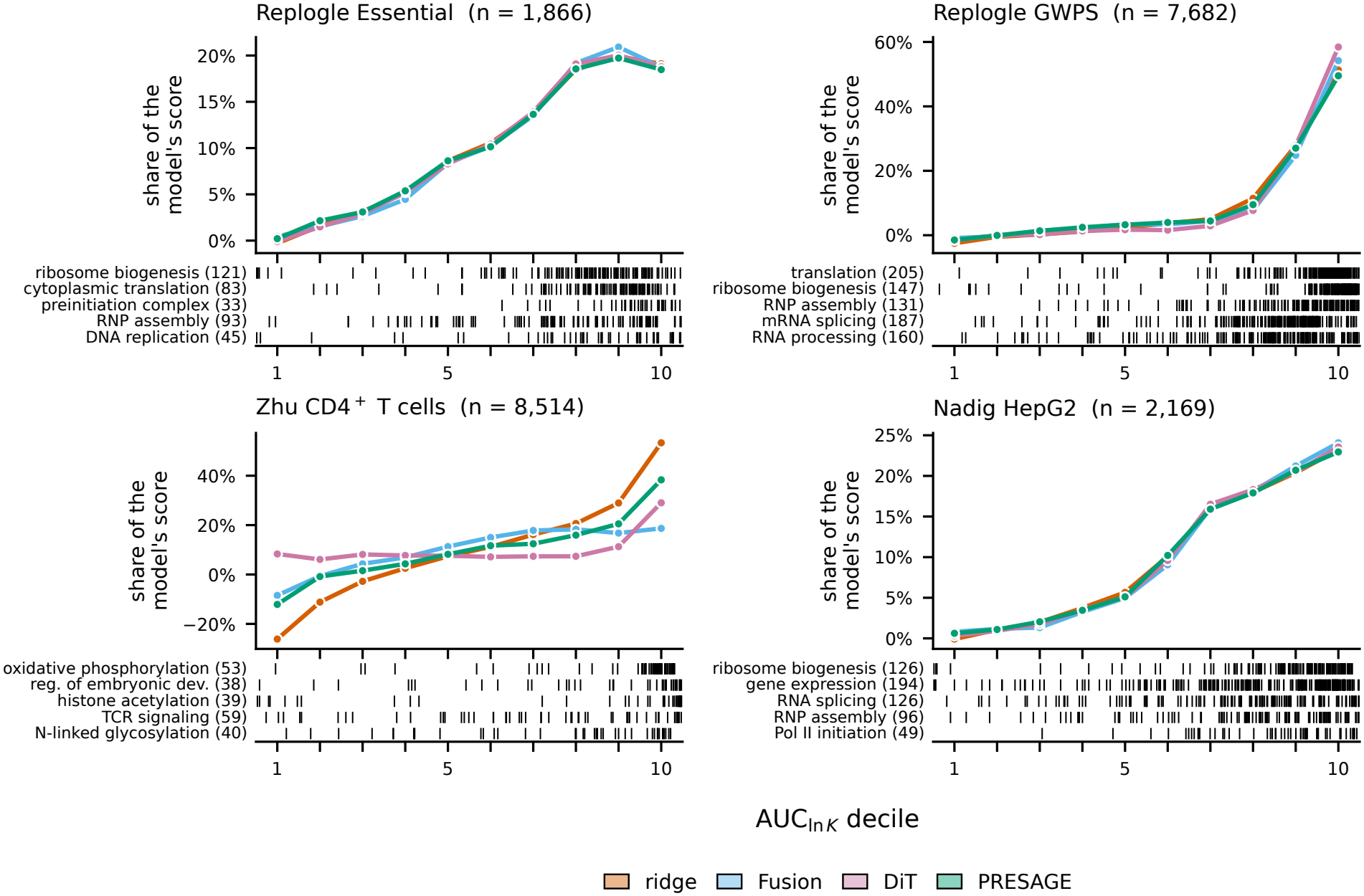
Well-aligned perturbations carry most of a model’s performance score. For each model, every alignment decile’s share of a model’s aggregate score (MPCS) on all perturbations. Below, a tick marks the alignment position of every perturbation in a GO biological process. The top five processes (by lowest FDR) of Figure S4 at FDR *<* 0.05 whose members are ≥ 0.25% of the screen’s perturbations (Methods § 8.4) are shown. Numbers following processes are the number of member perturbations.

Across all screens and models measured, the top three alignment deciles (30% of perturbations) carry a share of 44–103% of aggregate model performance, with a median of 60% (Table S6). The top decile alone carries a share of 4–58%, with a median of 24%. The most extreme example of this phenomenon is Replogle GWPS, where the top three deciles carry 86–94% of the score. The bottom five alignment deciles (50% of perturbations) carry a share of −30–43%, with a median of 16%. The bottom decile carries little across models and datasets (median share of −0.3%). Thus, perturbations requiring the least transformation carry the aggregate performance, while those requiring the most transformation contribute almost nothing.

We suspected that the highly aligned sets of perturbations contributing disproportionately large shares to model performance may be functionally related. To test this, we performed enrichment tests between well-aligned perturbations and GO Biological Processes [13,30] (Methods § 8.4). A one-sided Mann–Whitney test [31] tested whether process members were better aligned than other perturbations. The test surfaced processes related to essential cellular machinery (e.g., ribosome biogenesis, translation, spliceosome) in the Nadig and Replogle screens (Figure 3, Figure S3, Figure S4), T-cell receptor signaling in Zhu (Figure 3), and IFN signaling in the Jiang signaling screens (Figure S3). These are consistent with the transcriptomic results reported by the authors of the respective screens (Replogle et al. [1, Fig. 2E]; Zhu et al. [2, Fig. 3B]; Jiang et al. [32, Figs. 3G,H]).

The aligned processes carry a disproportionate share of the model’s score—for Replogle Essential, the union of the top 5 enriched biological processes carries 33.1–35.0% of the aggregate scores across models despite making up only 17.4% of the screen, roughly 1.9–2.0 times their share of perturbations (Table S7). This phenomenon is robust across screens and models, with well-aligned processes contributing between 1.5–4.4 (median=2.2) times their share of perturbations. A large chunk of benchmark performance therefore can be attributed to a few well-characterized, transcriptionally coherent responses which the embedding encodes well.

### Alignment ranks knowledge sources without training a model

Next, we investigated whether embeddings that were well aligned on average were more useful for perturbation prediction. Recent work by Cole et al. [12] selected well-performing embeddings by training kNN and linear Lasso models on the K562 Replogle Essential dataset. The models were trained on each embedding with 5-fold cross-validation. The embeddings were then ranked by each model’s held-out L2 error.

We compared embedding alignment to Cole et al.’s rankings by computing AUC_ln *K*_ between the K562 Replogle Essential responses and each of the 31 embeddings that apply to K562 (those built without cell-line data and those built from K562 cells). We restricted this analysis to the 1,618 perturbations covered by all 31 embeddings, so that every embedding was scored on the same perturbations. We summarized the alignment of each embedding as the mean of its per-perturbation AUC_ln *K*_ values. Embedding alignment was able to recapitulate Cole et al.’s published rankings computed by the kNN (*ρ*=−0.95) and Lasso (*ρ*=−0.81) models (Figure 4). Since the kNN does not transform the embedding to make predictions, its error tracking alignment serves as a consistent positive control. Lasso has no such restrictions: as a linear model, it can learn a linear transformation.

**Figure 4:**
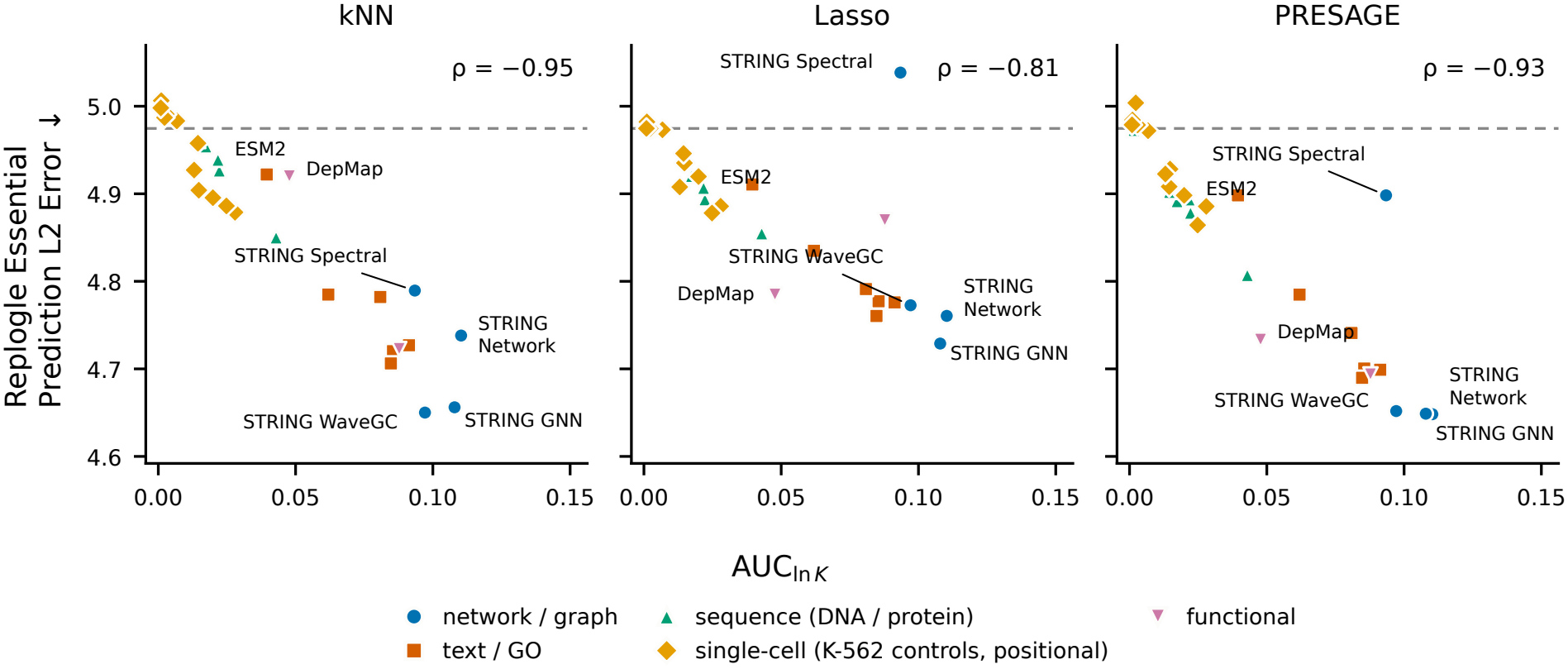
Alignment ranks embeddings the way a benchmark does, but without training a model. Alignment (AUC_ln *K*_, this study) on the x-axis, and the L2 error from Cole et al.’s [12] benchmark of embedding utility on the y-axis. Spearman *ρ* in each panel. Each point is one of Cole et al.’s 31 gene embeddings: its alignment (AUC_ln *K*_ over the 1,618 knockdowns covered by all embeddings) against the L2 error of kNN (left), Lasso (middle) and PRESAGE (right) on Cole et al.’s Replogle Essential benchmark, the mean over their five folds. Lower L2 is better. The kNN and Lasso values are taken from Cole et al. PRESAGE was trained on the same target and folds. As in Cole et al.’s benchmark, when an embedding does not cover the perturbation, the model predicts the training mean. The dashed line is the L2 of that training-mean prediction for every perturbation.

To test the robustness of this phenomenon in more capable models, we trained PRESAGE on Cole et al.’s targets and folds, on each of the 31 embeddings in turn. Despite PRESAGE being capable of non-linearly transforming the embedding space, embedding alignment remained predictive of performance (*ρ* =−0.93; Figure 4), ordering its error as closely as it ordered kNN’s. This result implies that in practice the usefulness of a prior embedding can be inferred from the alignment of its neighborhood structure with that of the responses.

The alignment ranking predictions for both Lasso and PRESAGE were affected by a single outlier embedding: STRING Spectral. Alignment predicted that models using it should perform better than they did. This is plausibly due to STRING Spectral’s geometry, as it is the only heavy-tailed embedding used (Methods § 8.5). Since kNNs are rank based, they are invariant to the magnitudes of the embedding values. Without the STRING Spectral embedding the correlations of model performance and alignment for Lasso and PRESAGE are stronger (*ρ*=−0.96 and *ρ*=−0.97, respectively).

### A neighborhood-averaging baseline matches or beats more sophisticated models

Given that a model’s per-perturbation performance reflects alignment between the embedding and responses, we benchmarked two alignment-inspired baselines against the four models tested here. Both predict responses using embedding neighborhoods alone. The first is a one-parameter kNN model (Methods § 6.2), which has been recently shown to perform similarly to more capable models [33]. Like alignment, it relies on ranks within the input embeddings, not on embedding values. However, AUC_ln *K*_ is a multiscale measure which assigns more weight to smaller neighborhoods (Methods § 4), while kNN weights all neighbors in its window equally. To weight close neighbors more heavily in a model, we propose a simple baseline: classic Nadaraya–Watson kernel regression (NWKR) [19, 20] with a kernel exponential in cosine similarity (Methods § 6.3). Analogous to a “soft” kNN, the NWKR is a one-parameter model which averages responses of training perturbations, weighted by a softmax of embedding cosine similarities. We also note that this functional form is the basis of softmax attention in transformer models [34].

Both of these simple models rely on similarity between embedding and response spaces. Neither uses a linear or non-linear transformation of the embedding space. Despite this apparent disadvantage, the simple NWKR baseline is significantly higher than the next-best model on 5 screens, and ties the next-best model on 8 screens. On larger screens like the Replogle and Nadig screens, the NWKR baseline significantly outperformed the next-best models (PRESAGE on Replogle GWPS, kNN elsewhere) by 5–8%, *p <*0.001 (Figure 5, Figure S5; Methods § 8.6). The NWKR baseline was not significantly higher on Zhu or any of the smaller screens (Figure S5).

**Figure 5:**
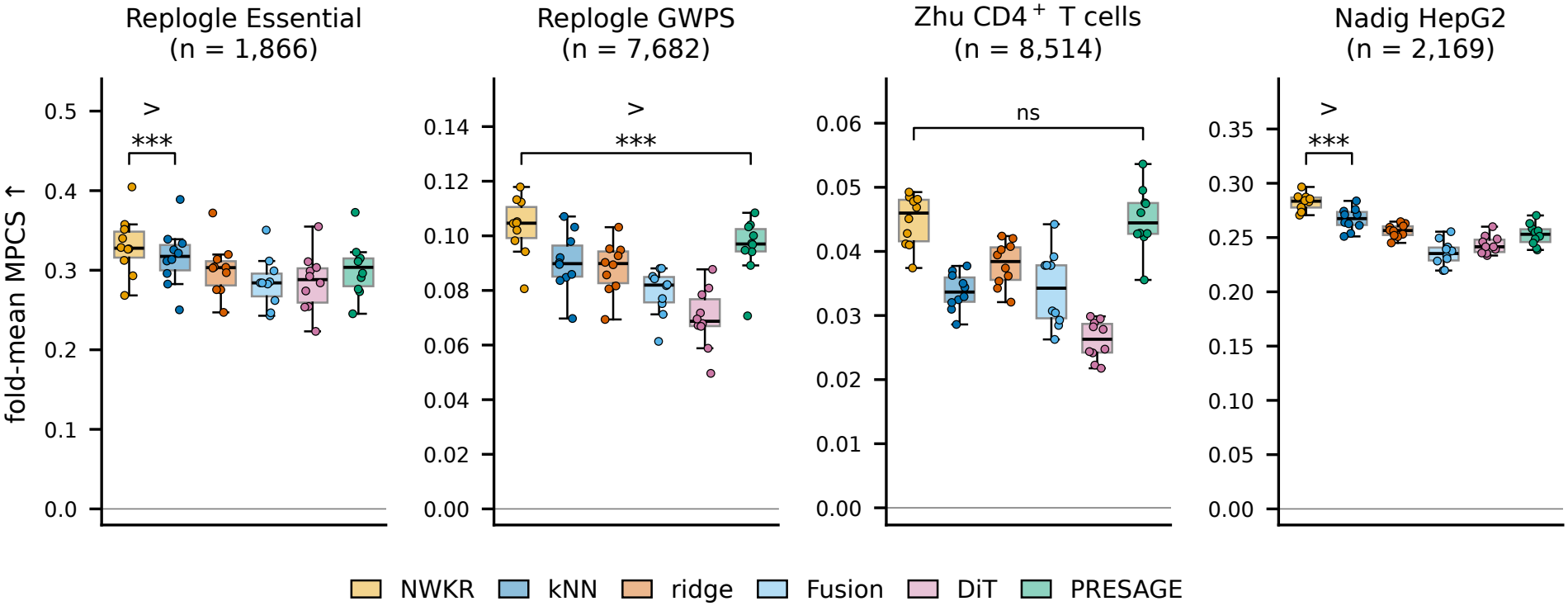
NWKR matches or beats the next-best model. Each point is the mean MPCS over the perturbations of one of the ten cross-validation folds. The NWKR predicts a held-out perturbation as a weighted average of the training perturbations’ responses, weighted by a softmax of embedding cosine similarities, with its temperature chosen on validation. The bracket (*<, >*) compares the NWKR with the next-best model, whichever of the kNN, ridge, Fusion, DiT and PRESAGE has the highest mean score on that screen. A two-sided paired bootstrap test is used to assess whether the NWKR’s mean per-perturbation score differs from the next-best model’s (10,000 resamples), with p-values adjusted by Benjamini–Hochberg over the 13 screens (Methods § 8.6); ^*∗*^*p <* 0.05, ^*∗∗*^*p <* 0.01, ^*∗∗∗*^*p <* 0.001, ns otherwise. Above the stars of a significant bracket, *>* marks that the NWKR (left box) has the higher mean and *<* that it has the lower. The other screens are in Figure S5.

## Discussion

Recent efforts to understand virtual cell models have shown that the transcriptomic responses of some perturbations are better predicted than others [35]. Understanding what stratifies these perturbations is critically important for the development of accurate virtual cell models. We use neighborhood alignment—an inexpensive, per-perturbation measure of similarity between the neighborhoods of a model’s input embeddings and perturbation response—to probe this question. We show that model performance rises with alignment across 13 datasets and four model architectures. Although capable of flexible transformations in principle, these models poorly predict perturbations with low alignment.

We find that a median of 60% of a model’s aggregate performance is carried by 30% of the perturbations with the highest alignment. Furthermore, we find that these perturbations are enriched for transcriptionally coherent biological processes (e.g., ribosome biogenesis). These well-aligned biological processes contribute a median of 2.2 times their share of perturbations to the performance of perturbation prediction models. An aggregate score, which is widely used by modern benchmarking efforts [12, 29], is therefore dominated by aligned perturbations. We recommend stratifying performance by alignment decile to reveal whether models predict poorly aligned perturbations.

We show that neighborhood alignment is predictive of embedding utility for perturbation prediction on a widely used screen (Replogle Essential). These results hold even for models capable of learning transformations (Lasso, PRESAGE), highlighting alignment’s value as a pre-modeling diagnostic. Our results imply that selection of embeddings well aligned to the target screen is important for perturbation prediction. We find a limitation of alignment in how it ranks outlier embeddings (e.g., STRING Spectral) because it uses the embedding only to rank neighbors.

After finding that well-aligned perturbations carry aggregate model performance, we tested a one-parameter NWKR model, which takes advantage of well-aligned neighbors where they exist. Despite being unable to learn transformations, this model ties or outperforms the five other model architectures tested on all 13 screens. We propose using this simple model as a baseline for future models to demonstrate improvement, specifically on perturbations with low alignment.

Our results showing four capable models (ridge, Fusion, DiT, PRESAGE) failing on poorly aligned perturbations leave unanswered questions about the root of the issue. These models appear to depend on neighborhood alignment in a similar way to neighborhood-aware baselines, which may suggest unused capacity. It is possible that predicting well-aligned perturbations is more important for existing training losses than learning transformations for other perturbations. In light of this, augmenting model architectures or training paradigms (e.g., sample weighting on less aligned perturbations) to make models learn the necessary transformations could be a way forward. Alternatively, the information needed for models to learn transformations could be lacking from the input embeddings. Using alignment to identify poorly aligned perturbations and building knowledge sources for them could be an interesting direction to recover performance on these perturbations.

While our results span a diversity of cell states, number of perturbations, and model architectures, most public Perturb-seq screens are in cell lines. The results are therefore less certain in primary cells. All models were additionally trained and tested on single screens, unlike recent efforts involving foundation models [36]. While foundation models trained across many cell types and conditions may relate differently to neighborhood alignment, recent work finds that the accuracy of a foundation-model decoder similarly decreases with distance to the nearest training response [37].

Across 13 screens and four architectures, a model’s performance on an unseen perturbation tracks that perturbation’s neighborhood alignment. On all of those screens, a one-parameter model that relies only on embedding neighbors matches or outperforms every other model tested. In short, predictable perturbations have good neighbors.

## Methods

## 1 Perturb-seq screens

We call a dataset spanning one cell type, analyzed as a single unit, a screen. Our analysis spanned 10 cell types from Replogle et al. [1], Nadig et al. [21], Norman et al. [38], Jiang et al. [32], and Zhu et al. [2] (Table 2). The five studies provide a total of 13 screens, which we use throughout the work. These screens are all public, have single-gene perturbations, and have at least 100 perturbations.

**Table 2:** The Perturb-seq screens. Cells are counted after each screen’s cell filters (Methods § 1). Targeted: number of perturbed genes. Scored: the number of perturbed genes after response construction filtering (Methods § 2). Response genes: the genes the models predict.

|  |  |  | cells |  | perturbations |  | response |
| screen | cell type | CRISPR | perturbed | control | targeted | scored | genes |
|---|---|---|---|---|---|---|---|
| Replogle Essential [1] | K562 | CRISPRi | 299,694 | 10,691 | 2,057 | 1,866 | 8,416 |
| Replogle GWPS [1] | K562 | CRISPRi | 1,914,250 | 75,328 | 9,866 | 7,682 | 8,128 |
| Replogle RPE1 [1] | RPE1 | CRISPRi | 236,429 | 11,485 | 2,393 | 2,106 | 8,683 |
| Nadig HepG2 [21] | HepG2 | CRISPRi | 140,497 | 4,976 | 2,393 | 2,169 | 9,494 |
| Nadig Jurkat [21] | Jurkat | CRISPRi | 250,943 | 12,013 | 2,393 | 2,164 | 8,747 |
| Norman [38] | K562 | CRISPRa | 57,831 | 11,855 | 105 | 102 | 22,297 |
| Jiang A549 [32] | A549 | CRISPRi | 134,161 | 9,634 | 181 | 180 | 12,259 |
| Jiang BxPC3 [32] | BxPC-3 | CRISPRi | 200,564 | 18,092 | 181 | 180 | 12,259 |
| Jiang HAP1 [32] | HAP1 | CRISPRi | 179,394 | 15,784 | 181 | 180 | 12,259 |
| Jiang HT29 [32] | HT-29 | CRISPRi | 238,824 | 20,023 | 181 | 180 | 12,259 |
| Jiang K562 [32] | K562 | CRISPRi | 137,058 | 9,917 | 181 | 180 | 12,259 |
| Jiang MCF7 [32] | MCF7 | CRISPRi | 168,248 | 10,819 | 181 | 180 | 12,259 |
| Zhu [2] | CD4<sup>+</sup> T (4 donors) | CRISPRi | 6,839,992 | 303,827 | 12,667 | 8,514 | 10,000 |

Most screens required minimal preliminary filtering (below) to prepare them for perturbation prediction. In all screens, guides against the same gene are pooled under one perturbation. We use the three Replogle screens and the Nadig screens as released.

The Norman et al. screen is a combinatorial screen. We filter to single perturbations consisting of a targeting guide paired with a negative-control guide.

Jiang et al. profiled six different cell lines, which we split into six screens (Table 2). Each cell line was screened under five treatments: IFN*β*, IFN*γ*, TGF*β*, TNF*α*, and insulin. Of the 218 target genes, 37 (17%) were screened with more than one treatment. We restrict each screen to perturbations targeted with a single treatment.

Zhu et al. released Perturb-seq data for four donors under three CD4^+^ T-cell stimulation conditions (Rest, Stim8hr, Stim48hr). We pool all four donors of a single condition (Stim8hr) into one screen and use donor as a covariate in our differential expression model (Methods § 2). We filter out cells that have no guide, more than one guide, have *>*5% mitochondrial reads, or *<*500 detected genes. We also drop the puromycin (PuroR) resistance transgene from the analysis.

## 2 Response construction

We define a response of a perturbation *p* as a *G*-dimensional vector **y**_*p*_ where each element represents a response gene’s expression change relative to control cells. We use a single pipeline to construct the response for 12 of the 13 screens (excluding Zhu). We first normalize the counts with CP10K followed by natural log1p. We continue by subtracting the mean of the control cells from every cell, taken within each treatment for Jiang. We next average the cells of each perturbation. We do not apply any further gene filters at this stage.

For the Zhu screen, we pseudobulk per donor and per guide, summing the raw counts. We first drop pseudobulks with fewer than 5 cells, then cells below the 0.5th percentile of total counts, and perturbations with *<* 3 (donor, guide) pseudobulks. We keep genes with a mean count between 1 and 10,000 that are detected in at least 1% of pseudobulks, and then subset to the top 10,000 highly variable genes with seurat_v3 [39] in Scanpy [40]. We split the perturbations into random groups of 50 and fit each group with 400 non-targeting control (NTC) cell pseudobulks of about 85 cells each. We then fit a negative binomial GLM with PyDESeq2 [41, 42] (`~n_cells + donor + perturbation`). We use the log2 fold change per gene rather than Zhu et al.’s default z-score. For all 13 screens, we keep only perturbations where the targeted gene is also a response gene (i.e., has a measured gene expression value). We also subset to response genes covered by the input embeddings (Methods § 3).

To evaluate embedding utility (Methods § 8.5), we use Cole et al.’s processed K562 Replogle Essential dataset (2,053 perturbations × 6,640 response genes) [12] (Methods § 9). The response is a pseudobulk difference in this dataset: log1p CP10K, averaging over GEM groups, followed by centering on the control pseudobulk. We do not process the dataset further.

## 3 Prior-knowledge embeddings

### 3.1 Genentech embeddings

We use the prior-knowledge embeddings released with PRESAGE [11]. The embeddings consist of 40 knowledge sources: 28 MSigDB gene-set collections [14], three STRING networks at various confidence levels [15], DepMap gene effects [16], four optical pooled screens (one from Funk et al. [23] and three from PERISCOPE [24]), three text embeddings [25, 26], and one protein language model (ESM) [27]. We match perturbations and response genes to embeddings by gene symbol. As in Littman et al. [11], any source with a dimensionality greater than 128 is reduced to 128 by PCA. The PCA is fit once per source on every gene the source embeds. The 32 sources that are already 128-dimensional are used as they are.

For every source, we restrict the source to the screen’s response genes. To standardize the scale of the sources such that no mean direction dominates the cosine, we z-score each of the 128 dimensions of every source over the covered response genes. A response gene a source does not cover receives a zero row in the embedding, which stays zero after the standardization. Alignment and every model except PRESAGE read the embeddings in this form; PRESAGE uses its own published per-source median-norm rescaling (Methods § 6.6).

Alignment, NWKR, kNN, ridge, and DiT receive the 40 standardized sources concatenated into 5,120-dimensional vectors for every perturbation; Fusion and PRESAGE receive a per-perturbation 128 × 40 embedding tensor instead (Methods § 6).

### 3.2 GenBio AI embeddings

For the embedding benchmark (Figure 4), we use the embeddings released by Cole et al. We use the 31 embeddings that apply to K562, which consist of cell-line-independent embeddings as well as K562-control single-cell embeddings. For alignment, we do not reduce the dimensionality of these embeddings (128–4,352 dimensions). We use Cole et al.’s target, folds, metric, and coverage rule when training on these embeddings (Methods § 8.5).

## 4 Neighborhood alignment

### 4.1 Per-perturbation AUC_ln *K*_

Each perturbation *p* has an embedding vector **e**_*p*_ ∈ ℝ^*D*^, where *D* is the dimensionality of the embedding (Figure 1a), and a response vector **y**_*p*_ ∈ ℝ^*G*^, where *G* is the number of response genes measured (Figure 1b). Alignment uses the same 10-fold partition as the models (Methods § 7). Each perturbation *p* is scored once when *f*, the fold to which it belongs, is held out. The candidate neighbors are *T*_*f*_, the perturbations in the remaining folds with the validation set *V*_*f*_ (Methods § 7) left out. The perturbation *p* does not rank itself or other held-out perturbations. There are *M* = |*T*_*f*_ | training candidates, about 80% of the screen’s perturbations.

We define a neighborhood in the embedding space 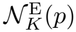 as the set of *K* perturbations with the most similar directional representations to *p*, and a neighborhood in the response space 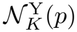 as the set of *K* perturbations with the most similar directional responses to *p*. We measure similarity with cosine, *s*(**a, b**).

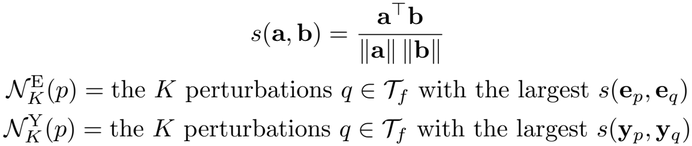

**e**_*p*_ is the target gene’s row of the concatenated, standardized embedding (Methods § 3). Every perturbation is covered by at least one source in the embedding. **y**_*p*_ is the target gene’s response vector (Methods § 2).

We develop a per-perturbation version of Lee et al.’s neighborhood preservation measure [17,43] to obtain a measure of neighborhood alignment for a perturbation. Following Lee and Verleysen [17], *Q*_*p*_(*K*) is the fraction of *p*’s *K* nearest neighbors in the embedding that are also among its *K* nearest in the response. To account for random similarity, the chance-corrected overlap ℛ_*p*_(*K*) [43] is computed such that random rankings give an expected value of ℛ_*p*_(*K*) = 0 and identical neighborhoods give ℛ_*p*_(*K*) = 1.

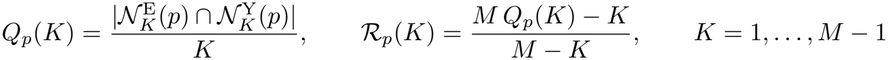

We follow Lee et al. [18] for *K* weighting of the AUC_ln *K*_ measure: ℛ_*p*_(*K*) gets weight 1*/K*, such that small neighborhoods get the most weight. The result is divided by 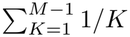 as a normalization step, which makes screens of different sizes comparable. The result is a per-perturbation measure which is 0 at chance and 1 when the neighborhoods are identical at every scale.

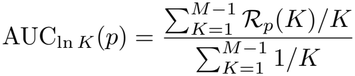

Candidates with equal similarity are ordered by an unstable argsort for computational efficiency. Exact ties are rare and are broken arbitrarily.

### 4.2 Projected alignment

We compute projected alignment 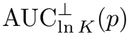 per perturbation and compare it to AUC_ln *K*_(*p*). 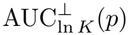 is AUC_ln *K*_(*p*) with the mean response over *T*_*f*_ projected out of the response of *p* and of every candidate *q* ∈ *T*_*f*_, each **y**_*q*_ replaced by 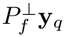:

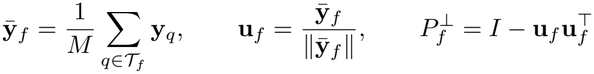

The embedding is unchanged. Alignment and projected alignment agree closely in all 13 screens (Spearman *ρ* 0.81–0.99) (Figure S6). We therefore use the original AUC_ln *K*_, as it describes the response as constructed.

## 5 Evaluation metrics

As observed effect sizes are not equally reliable across perturbations [21], we focus solely on directional metrics like cosine similarity and Pearson correlation. These metrics have been shown to be inflated by the mean response [8] across many Perturb-seq screens.

As a guard against these artifacts, previous work has recommended the use of weighted or centered directional metrics [8, 9, 28] to down-weight uninformative genes or shift the frame of reference, respectively. The mean-centered cosine as recommended by Viñas Torné et al. [8] can inflate model performance (Figure S7) on low-alignment perturbations.

We report the mean-projected cosine similarity (MPCS) as our main metric. MPCS removes the direction of the mean response over the training perturbations from the predictions and targets. The remaining score is specific to each perturbation. As a consequence, it tracks alignment more closely (Figure S8). We write the cosine similarity *s* as in Methods § 4.1 and the training mean 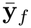, its unit vector **u**_*f*_ and the projection 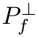 as in Methods § 4.2.

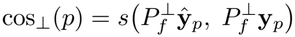

We also report a weighted Pearson correlation [28]. To compute the weights, we use a Welch’s t-statistic comparing *p*’s log1p CP10K cells against the other perturbed cells in the screen, with control cells excluded. For the Jiang screens, we subtract the matched treatment’s control shift from each cell. This shift is computed by subtracting the control mean over all treatments from the control mean of the cell’s treatment. For the Zhu screen, we pool the cells of all four donors that pass the pseudobulk cuts of Methods § 2. Following previous work [10], for each perturbation *p*, the |*t*| of its *G* response genes are min-max scaled to [0, 1] across genes, squared, and normalized to sum to 1, yielding the weights *ω*_*pg*_. The weights concentrate the score on the genes that distinguish *p* from other perturbations.

The weighted Pearson *r*_*ω*_ is then:

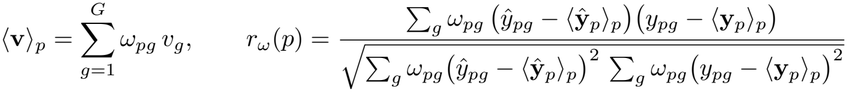

A perturbation’s score is then the 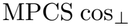 or weighted Pearson *r*_*ω*_ of its prediction by a model trained on *T*_*f*_, where *f* is the fold containing the perturbation (Methods § 7). An entire screen’s performance is the mean over all its perturbations.

## 6 Models

Every model predicts the response **ŷ**_*p*_ ∈ ℝ^*G*^ of a held-out perturbation *p* (Methods § 2) using its target gene’s embedding as an input. Every model receives the same *G* × 128 × 40 embedding tensor (Methods § 3) and reads the target perturbation’s slice of it. The kNN, NWKR, ridge and DiT z-score and concatenate the sources exactly as alignment does: they read the standardized embedding **e**_*p*_ ∈ ℝ^5120^ with a 128-dimensional block corresponding to a source which is set to 0 where the source does not cover the gene. Fusion reads the same z-scored blocks as 40 separate tokens, and PRESAGE reads the 40 sources with its own normalization (below). For each fold *f*, a model is fit on *T*_*f*_.

### 6.1 Ridge

Ridge regression predicts the response as a linear function of the embedding,

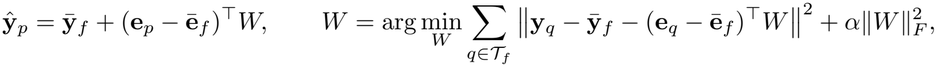

where 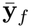 and ē_*f*_ are the mean training response and embedding. One penalty *α* is shared by all *G* response genes. We solve it in the dual, 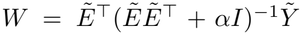, where 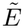 and 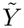 are the centered training embeddings and responses. As *α* → ∞, the prediction becomes the training mean. We select *α* from {10^*−*2^, 10^*−*1^, …, 10^11^} (14 values).

### 6.2 kNN

The kNN ranks the training perturbations by the cosine similarity *s*(**e**_*p*_, **e**_*q*_) of their embeddings to *p* (Methods § 4.1), and predicts the mean response of the *K* most similar,

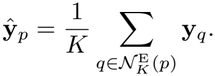

We select *K* from {5, 10, 25, 50, 100, 250, 500, 1000, 2000}, restricted to values no larger than *M*. At *K* = *M* the prediction is the training mean.

### 6.3 Nadaraya–Watson Kernel Regression

The NWKR replaces the kNN’s hard neighborhood with weights on every training perturbation. Nadaraya–Watson is a family of estimators indexed by a non-negative kernel *κ*,

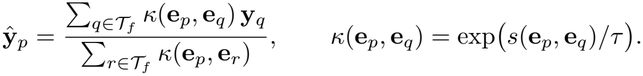

We take *κ* exponential in the cosine similarity *s*, so that this baseline uses the embedding through the same cosine neighborhoods as alignment and the kNN. The temperature *τ* is its only parameter. As *τ* → 0 it becomes the nearest-neighbor (*K* = 1) predictor (when the nearest neighbor is unique), and as *τ* → ∞ it becomes the training mean. We select *τ* from 33 log-spaced values between 10^*−*3^ and 10^1^, densest between 10^*−*2^ and 10^*−*0.5^.

### 6.4 Fusion

The Fusion model is our PyTorch port of the attention fusion model (`simple`) of Cole et al. [12], with their defaults unless stated. Each of the 40 sources is one token: the source’s 128-dimensional block of **e**_*p*_ passes through its own linear layer to width *d* = 100, with dropout 0.1. A learned context vector (LayerNorm, dropout 0.1) is added to every token, including a prepended learned CLS token. Four post-LayerNorm transformer encoder layers (5 heads, GELU feed-forward of width 2*d*, Xavier-uniform initialization) attend over the CLS and source tokens; a source that does not cover the target gene is masked out of attention. The CLS output passes through one linear layer to the *G* response genes. The loss is the mean over perturbations of the L2 norm of the residual. We train with Adam, a linear warm-up of the learning rate over 5 epochs, and gradient-norm clipping at 1, for at most 300 epochs. Training stops 25 epochs after the best validation MPCS, and the weights of that epoch are kept. We select the learning rate {10^*−*3^, 3 × 10^*−*4^}, batch size {16, 64} and encoder dropout {0, 0.1} (8 configurations).

### 6.5 DiT

DiT is our PyTorch port of the flow-matching model of Cole et al., a conditional flow from control cells to perturbed cells with a diffusion-transformer backbone [22]. It is trained on single cells and predicts a perturbation’s response from generated cells. Cells are log1p CP10K on the response genes (Methods § 2). We z-score each gene and project onto 50 principal components, both fit on the cells of the training perturbations and all control cells (a 200,000-cell subsample on GWPS and the four Zhu donor screens), and scale the coordinates to [−1, 1] by one global minimum and maximum of all training and control cells.

The 50 coordinates of a cell are 50 one-channel tokens of a DiT with depth 4, width 128, 4 heads and MLP ratio 4. The target gene’s embedding **e**_*p*_ is reduced to *z* dimensions by a PCA fit on the training perturbations and divided by its root mean square over them. The flow time and this conditioning vector each drive an adaLN-Zero modulation, and the two are summed in every block (dropout 0.1 on the conditioning modulation). For a control cell **x**_0_ and a perturbed cell **x**_1_, the model learns the velocity of the straight path **x**_*t*_ = (1 − *t*)**x**_0_ + *t***x**_1_, *t* ~ *U* (0, 1), with a squared-error loss on **x**_1_ − **x**_0_. Each training example pairs a random control cell with a random cell of a uniformly chosen training perturbation.

We train with AdamW (weight decay 10^*−*4^), with a batch size of 256, gradient-norm clipping at 1, a linear warm-up over the first 0.1% of steps, and at most 100 epochs. Every 2 epochs, we generate 128 cells for each validation perturbation and compute the validation MPCS of their pseudobulks. Training stops when the validation score has not improved for 25 epochs, and the weights of that epoch are kept.

For a held-out perturbation, we integrate the learned velocity from 512 random control cells with 20 midpoint steps, map the generated cells back to gene space, and subtract the control mean from their mean. We select the learning rate {10^*−*3^, 3×10^*−*4^, 10^*−*4^} and the conditioning width *z* ∈ {32, 128} (6 configurations). To limit compute, DiT selects hyperparameters with only 3 of the 10 folds held out (Methods § 7).

#### Donor-level training on Zhu

The response of the Zhu screen is a DESeq2 fold change of pseudobulks, which a cell-level model cannot predict directly. We train DiT on each donor separately and turn its predictions into fold changes with Zhu et al.’s DESeq2 design.

1. For each donor, we build a Zhu donor screen from its Stim8hr cells: log1p CP10K on the measured genes the embeddings cover, with each perturbation’s response its mean minus the control mean, and the donor’s own ten folds.
2. For each donor and each of the ten folds, we train DiT as above with that fold held out at a learning rate of 10^*−*3^ and *z* = 128, with no search (the cell PCA is fit on a 200,000-cell subsample). For each held-out perturbation, we generate 512 cells and take the mean of exp(*x*) − 1 of their gene-space reconstructions and clip to 0 to generate pseudobulks in CP10K.
3. Every real (donor, guide) pseudobulk of a predicted perturbation is replaced by the generated profile, as fractions of the Zhu gene panel, scaled to that pseudobulk’s own panel total and rounded to counts. Cell counts and control pseudobulks stay real. A (donor, perturbation) that DiT did not predict is dropped.
4. We run Zhu et al.’s grouped DESeq2 (Methods § 2) on these counts. A perturbation’s log2 fold change is DiT’s prediction.

### 6.6 PRESAGE

We use our PyTorch reimplementation of PRESAGE [11], ported from the authors’ code. PRESAGE reads the 40 sources at width 128 without our z-score: it divides each source by the median over genes of the L2 norm of its rows. Each source passes through its own two-layer MLP (hidden width 128, BatchNorm, LeakyReLU) to width 512. A source that does not cover the perturbed gene is set to zero. The source representations are pooled by a two-layer graph attention network (5 heads) with every source connected to one aggregation node. The GAT output is blended (weight 0.85) with a skip term: a weighted sum of the present sources, with weights from a softmax (temperature 0.1) over learned per-source scores. A linear layer maps the pooled 512-dimensional representation to the *G* response genes. We train with AdamW on the mean squared error for at most 300 epochs. Training stops when the validation MPCS has not improved for 10 epochs, after at least 5 epochs; at the large batch size on the screens with a few hundred perturbations or fewer (Norman and Jiang), both are 50 epochs. We select the learning rate {10^*−*3^, 3 × 10^*−*4^}, weight decay {0.01, 1} and batch size (small, 15–32, or large, 255–256) (8 configurations).

## 7 Cross-validation and model selection

Each screen’s perturbations are randomly shuffled once with seed 434 and partitioned into 10 folds (fold sizes differ by at most one perturbation). Each fold is held out once as the test set, so every perturbation is tested exactly once. Every model is tested on identical folds. The Zhu donor DiT (Methods § 6.5) is the exception. It trains on cells before pseudobulking; each donor has its own ten folds over its perturbations. The per-donor response genes are not restricted to the 10,000 HVG filter of the DESeq2 response (Methods § 2).

A validation set *V*_*f*_ for each fold *f* is an 11.11% seeded random selection of the training perturbations. Because it depends only on the partition and seed, *V*_*f*_ is shared by every model and hyperparameter setting. Models use one hyperparameter selection per screen for every held-out fold.

We score every configuration of the model’s grid (Methods § 6) and keep the one with the highest mean validation MPCS (Methods § 5) averaged over *V*_1_–*V*_10_. DiT searches with only folds 1–3 held out (averaged over V_1_–V_3_), and on the Zhu donor screens it is not searched at all. The training length of each run is not part of the grid. Fusion, DiT, and PRESAGE each choose it within a run on *V*_*f*_, where *f* is the fold the run holds out. We then run every chosen configuration with each of the ten folds held out.

## 8 Analyses

### 8.1 Alignment deciles and score correlation

Each perturbation’s AUC_ln *K*_ is computed with *T*_*f*_ as neighbor candidates, where *f* is the fold containing the perturbation (Methods § 4.1). Alignment deciles are then cut over the whole screen, pooled over all folds. Decile 1 is composed of the least aligned perturbations and decile 10 is made up of the most. Alignment ties are rare and are broken by row order in the screen’s table. Comparisons between models within a decile are on the same perturbations, as all models share the deciles.

The Spearman correlation *ρ* between the alignment and the model’s MPCS is computed across all perturbations (pooled across folds) within a screen with `scipy.stats.spearmanr` [44].

### 8.2 Confounder control

We test four plausible per-perturbation covariates: reproducibility, effect size, cell count, and embedding coverage. We define reproducibility as the split-half correlation of a perturbation’s response, effect size ∥**y**_*p*_∥ as the Euclidean norm of the target perturbation’s response, cell count as the number of cells averaged for the target perturbation’s pseudobulk, and embedding coverage as the number of sources (1–40) that embed the target perturbation. The Zhu screen cells are counted after the pseudobulk cuts (Methods § 2), pooled over donors. These covariates could affect both a perturbation’s alignment and its score: a noisy response has unreliable neighbors and is harder to predict, and a poorly embedded gene has a weak embedding neighborhood and is a weak model input.

To compute a perturbation’s reproducibility, we split its cells in half (ten draws, seed 434–443) within each guide. Control cells are split into two disjoint sets of 40% each. Each perturbation half is averaged and centered on one of the control sets. The Jiang cells are split and centered within their treatments. The Pearson correlation *r* over genes between the two halves is averaged over all ten draws. The mean *r* is corrected to a full-depth correlation with Spearman–Brown: 2*r/*(1 + *r*) [45, 46]. Reproducibility is only computed for perturbations with ≥ 10 cells per half from guides with ≥ 8 cells.

The cells in the Zhu screen are split in half (one draw) inside every (donor, guide) pseudobulk, and each half is run through DESeq2 with its control cell half. Similar to the other screens, the resulting log2 fold change vectors are correlated over genes and Spearman–Brown corrected. A gene that one half does not test is set to 0 in that half. Perturbations missing from either half are not given a reproducibility.

To test whether alignment correlates with model performance beyond these four covariates, we compute partial Spearman correlations conditioning on each covariate alone and on all four together. Partial correlations on all four covariates are computed for perturbations that have every covariate. We regress the alignment ranks and the score ranks on the covariate ranks by least squares with an intercept. The partial correlation is the Pearson correlation of the two sets of residuals.

### 8.3 Score share and enrichment

To determine the performance of sets of perturbations relative to aggregate performance, we calculate the share of the score the set carries. We define the share and enrichment of a set of perturbations S as:

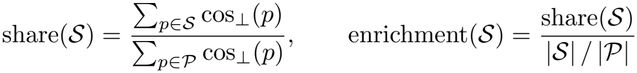

where as before, cos_*⊥*_(*p*) is the MPCS of perturbation *p*’s predicted and observed responses and *P* is the set of all perturbations in the screen. The share of a set of perturbations is the fraction of the aggregate performance the set carries, and enrichment is how much more performance the set carries relative to its share of perturbations. An enrichment of 1 means the set carries the expected amount of performance given its fraction of the data.

When the sets *S* = *D*_*d*_ are perturbations in the alignment decile *d*, the shares sum to 1 over the 10 deciles (Figure 3). A model whose score does not correlate with alignment is expected to have enrichment 1 for every decile. A decile with a negative mean score has a negative share, and the other deciles then sum to more than 1. For the GO processes, *S* is the set of process members (Methods § 8.4).

### 8.4 GO processes of the aligned perturbations

We use the GO Biological Process 2023 library [13, 30] from Enrichr [47, 48] (5,407 terms). In every screen, the universe is the set of all perturbed genes with at least one annotation in the library. Each term is restricted to the universe and tested if 5–500 members remain.

For each term, a one-sided Mann–Whitney test [31] (`scipy.stats.mannwhitneyu` [44]) is run to compare the AUC_ln *K*_ of the term’s members against the AUC_ln *K*_ of the other universe genes. The effect size is 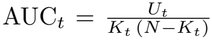, where *U*_*t*_ is the Mann–Whitney statistic of the term’s *K*_*t*_ members against the other *N* − *K*_*t*_ universe genes. The AUC_*t*_ is the chance that a member is more aligned than a non-member; a value of 0.5 means there is no shift. P-values are corrected with Benjamini–Hochberg [49] over every tested term. Many significant terms describe the same process. To show distinct processes, we use GO-slim grouping (goslim_generic.obo). Each GO BP term maps to the slim ancestor term with the fewest descendants in the full ontology, go-basic.obo, with ties broken by GO ID. We use the same links as GO’s own slim mapping: `is_a, part_of, regulates, positively_regulates, negatively_regulates.` We exclude the root, `biological_process`, from the categories. A term that is itself a slim term, without a slim ancestor, or with an obsolete ID is its own category.

We then select terms in order of increasing FDR (ties broken by p-value, then by name). A term is kept unless a previously kept term has the same category or overlaps it by ≥ 0.5 where,

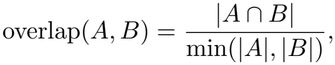

with *A* and *B* as the two terms’ members in the universe.

A kept term is shown if its FDR is below 0.05 and it has at least 0.25% of the screen’s perturbations as members. The filter is applied after FDR correction. This guards against very small processes in the larger screens. We show up to five such terms in FDR order (Figure 3). Figure S4 shows the ten terms with the lowest FDR, without the FDR or size filter, at their AUC_*t*_.

### 8.5 Alignment as an embedding benchmark

For each embedding, we compute the alignment as the mean per-perturbation AUC_ln *K*_ over the perturbations in our processed Replogle Essential screen (Methods § 2) covered by all 31 embeddings (1,618 of 1,866). The alignment is computed over all covered perturbations; no fold partition is used. The lowest coverage of a screen by one embedding is 92.9% from the scGPT [6], PCA [12], scPRINT [50], Geneformer [51] and TranscriptFormer [52] embeddings. Each embedding is z-scored per dimension over the common set (Methods § 3). The embeddings are used at full width (128–4,352 dimensions).

The kNN and Lasso L2 values used are Cole et al.’s published values [12] (Methods § 9). We reproduce Cole et al.’s pipeline to obtain PRESAGE’s L2s for all 31 embeddings. We use Cole et al.’s target (2,053 perturbations and 6,640 response genes) and the same five folds used in their work. Each embedding is reduced to 128 dimensions with PCA. PRESAGE uses GAT pooling (5 heads) and is trained with AdamW (learning rate 10^*−*3^, batch size 256) on the mean squared error for at most 50 epochs, stopping when the validation loss has not improved for 5 epochs. For each fold, we draw a validation set of 11.11% of the perturbations in the other four folds, as Cole et al.’s folds have no validation set. For a perturbation that is not embedded, we predict the mean response of the training perturbations when its fold is held out, as in Cole et al.’s work. We compute the L2 norm of the error over 6,640 genes, averaged over held-out perturbations and over the five folds. This makes the PRESAGE runs directly comparable to Cole et al.’s kNN and Lasso runs.

To test whether alignment predicts an embedding’s utility, we compute the Spearman correlation *ρ* between alignment and L2 over the 31 embeddings and over the 30 without STRING Spectral.

To characterize the STRING Spectral embedding, we measure the share of the total squared row norm held by the top 1% of rows. The STRING Spectral embedding has a share of 0.658, with median excess kurtosis 845. The three other graph embeddings used (STRING Network, STRING WaveGC, and STRING GNN) have shares 0.019–0.029, with kurtosis 0.2–0.3. Lasso and PRESAGE exhibit worse performance using this embedding than alignment predicts, consistent with its heavy tail.

### 8.6 NWKR vs. the next-best model

We compare the NWKR with the five other models (kNN, ridge, Fusion, DiT, and PRESAGE). Among these five models, the one with the highest mean MPCS over the screen’s perturbations, pooled across all folds, is chosen as the *next-best model*.

We test whether the NWKR’s mean score is significantly different from the next-best model’s with a two-sided paired bootstrap. For each of the screen’s perturbations, we compute the difference between the NWKR’s score and the next-best model’s score. We resample the screen’s perturbations with replacement 10,000 times (seed 434) and take the mean difference of each draw. The p-value is twice the smaller of the shares of resample means at or below zero and at or above zero, with a floor of 10^*−*4^ and a ceiling of 1. P-values are corrected with Benjamini–Hochberg [49] over the screens.

## 9 Data availability

All data used in this study are publicly available; no new data were generated.

- Replogle Essential, GWPS and RPE1 [1] and Norman [38]: the scPerturb collection [53], Zenodo record 7041849 (https://zenodo.org/records/7041849); files `ReplogleWeissman2022_K562_essential.h5ad, ReplogleWeissman2022_K562_gwps.h5ad, ReplogleWeissman2022_rpe1.h5ad and NormanWeissman2019_filtered.h5ad.`
- Nadig HepG2 and Jurkat [21]: GEO `GSE264667; files GSE264667_hepg2_raw_singlecell_01.h5ad and GSE264667_jurkat_raw_singlecell_01.h5ad`.
- Jiang [32]: the PerturBench processed release [29] on Hugging Face (https://huggingface.co/datasets/altoslabs/perturbench); file `jiang24_processed.h5ad.gz`.
- Zhu [2]: the public S3 bucket `s3://genome-scale-tcell-perturb-seq/marson2025_data/`; files `D1_Stim8hr.assigned_guide.h5ad to D4_Stim8hr.assigned_guide.h5ad`.
- PRESAGE gene embeddings (40 sources) [11]: Zenodo record 15587986 (https://zenodo.org/records/15587986).
- Cole et al.’s gene embeddings and Replogle Essential target [12]: `Hugging Face dataset genbio-ai/foundation-models-perturbation` (https://huggingface.co/datasets/genbio-ai/foundation-models-perturbation), revision d67ba210.
- Cole et al.’s kNN and Lasso L2 values [12]: `results/scores/essential_lfc.csv` in the GitHub repository `genbio-ai/foundation-models-perturbation` (https://github.com/genbio-ai/foundation-models-perturbation), commit `8bae5b46`.
- GO Biological Process 2023 gene-set library: Enrichr [47, 48] (https://maayanlab.cloud/Enrichr/).
- GO ontology (`go-basic.obo`) and generic GO slim (`goslim_generic.obo`) [13, 30]: GO release 2026-08-05 (https://release.geneontology.org/2026-08-05/).

## 10 Code availability

All code required to reproduce this work will be released publicly.

## Acknowledgements

The authors would like to thank the members of the Platig lab for helpful discussion. JP and BCJ acknowledge funding from NHLBI (R01HL176576).

## Supplementary material

**Figure S1:**
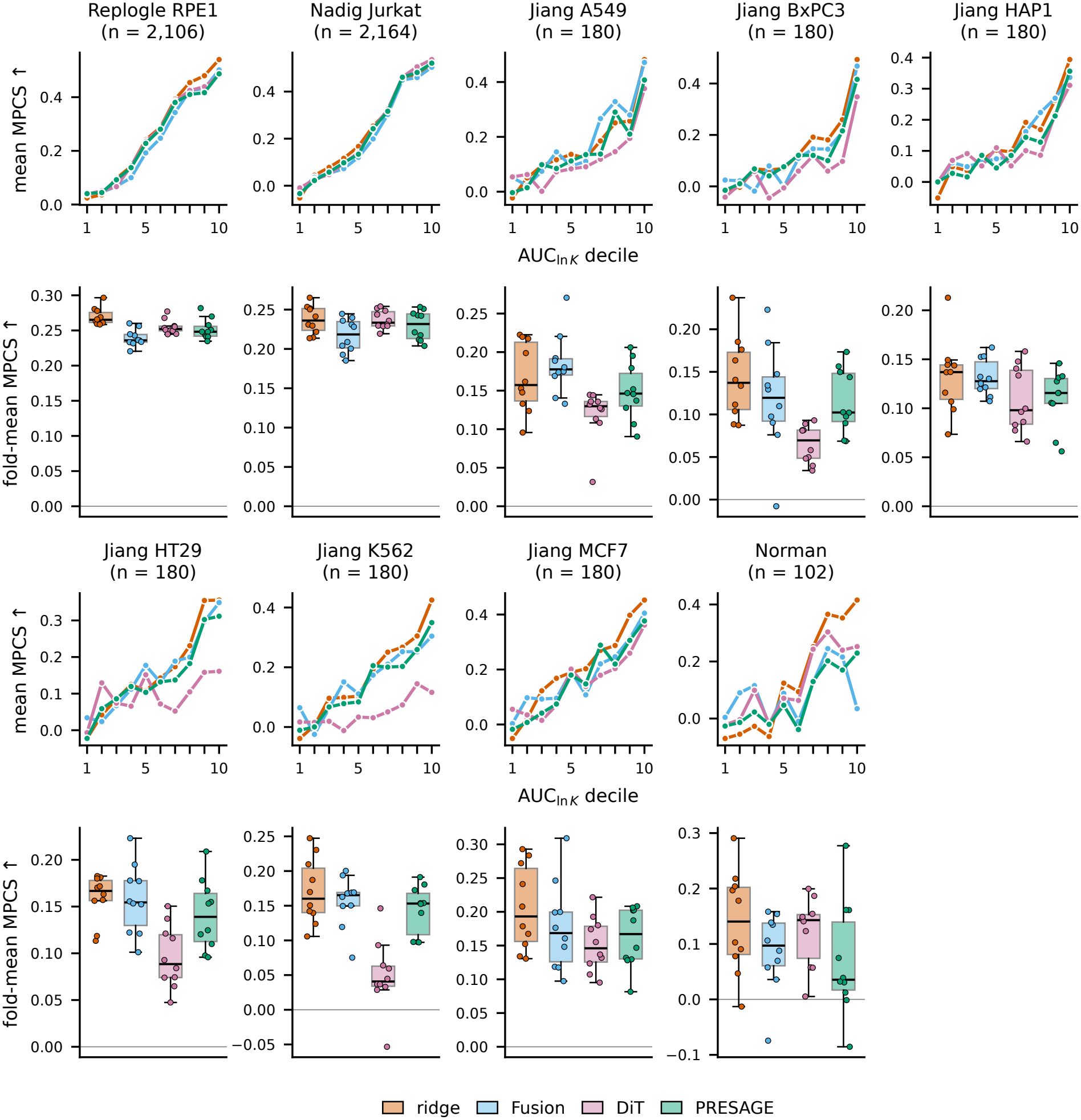
Model performance tracks alignment in the remaining screens. As in Figure 2, for Replogle RPE1, Nadig Jurkat, Jiang A549, Jiang BxPC3, Jiang HAP1, Jiang HT29, Jiang K562, Jiang MCF7 (Jiang screens all on treatment-matched controls), and Norman (single perturbations only).

**Figure S2:**
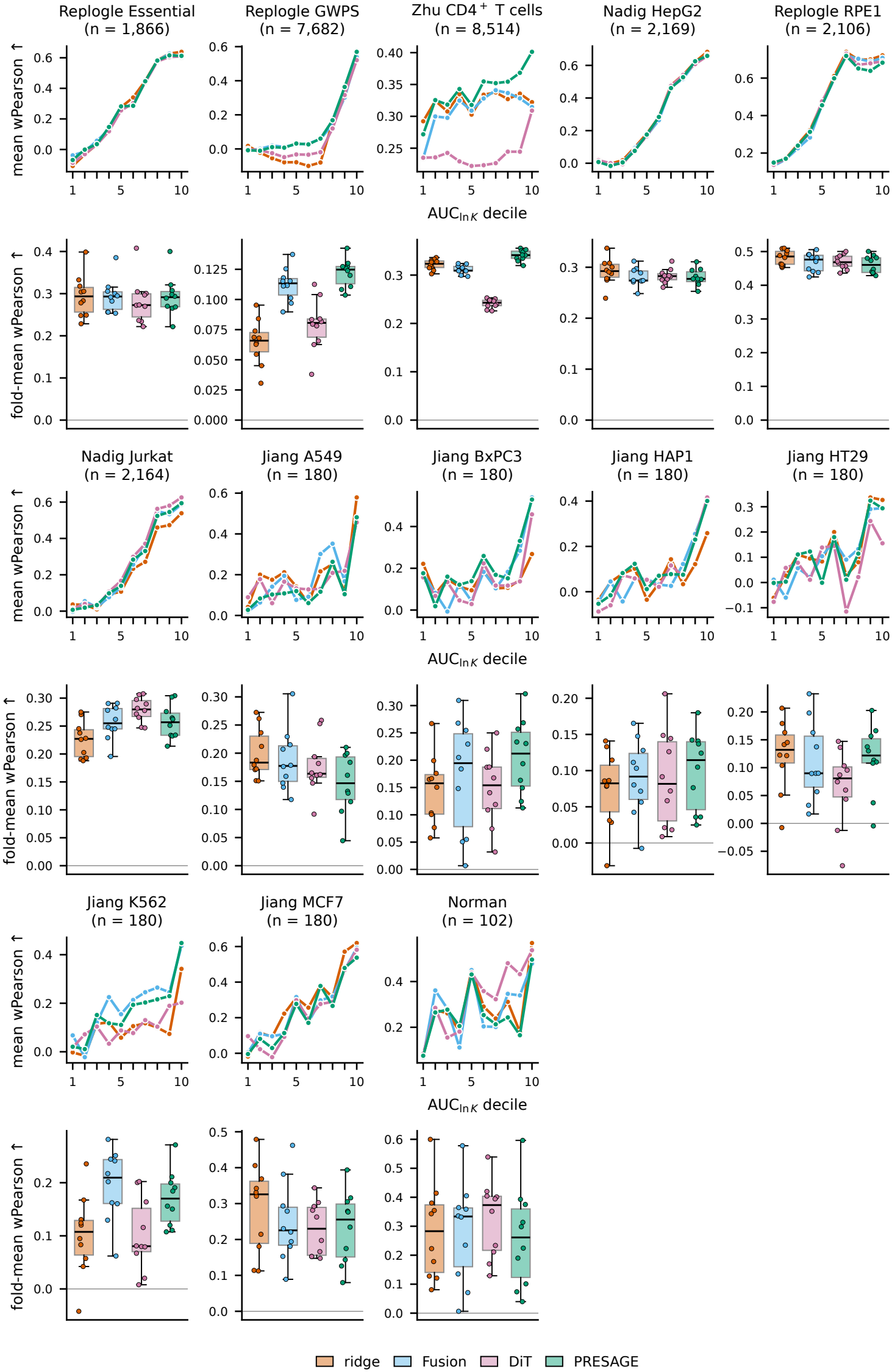
Model performance with wPearson tracks alignment. As Figure 2 and Figure S1, with wPearson in place of the MPCS. wPearson is the Pearson correlation, over genes, of a held-out perturbation’s predicted and actual response against control, each gene weighted by its t-statistic weight (Methods § 5). Top: the mean wPearson of each alignment (AUC_ln *K*_) decile’s held-out perturbations, for ridge, Fusion, DiT and PRESAGE. Bottom: each point is the mean wPearson over the perturbations of one of the ten cross-validation folds.

**Figure S3:**
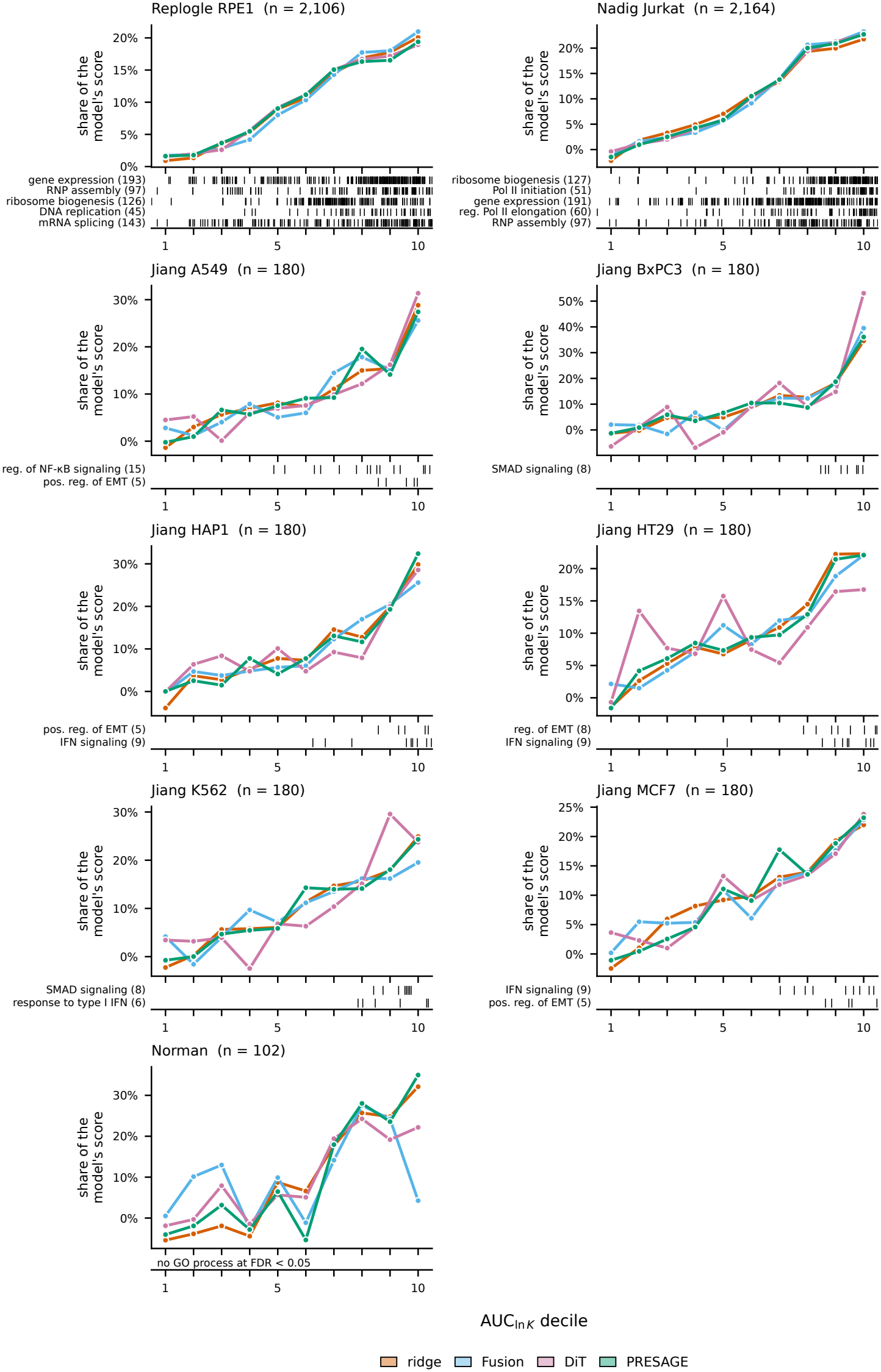
Score shares by alignment decile in the remaining screens. As in Figure 3, for the screens of Figure S1.

**Figure S4:**
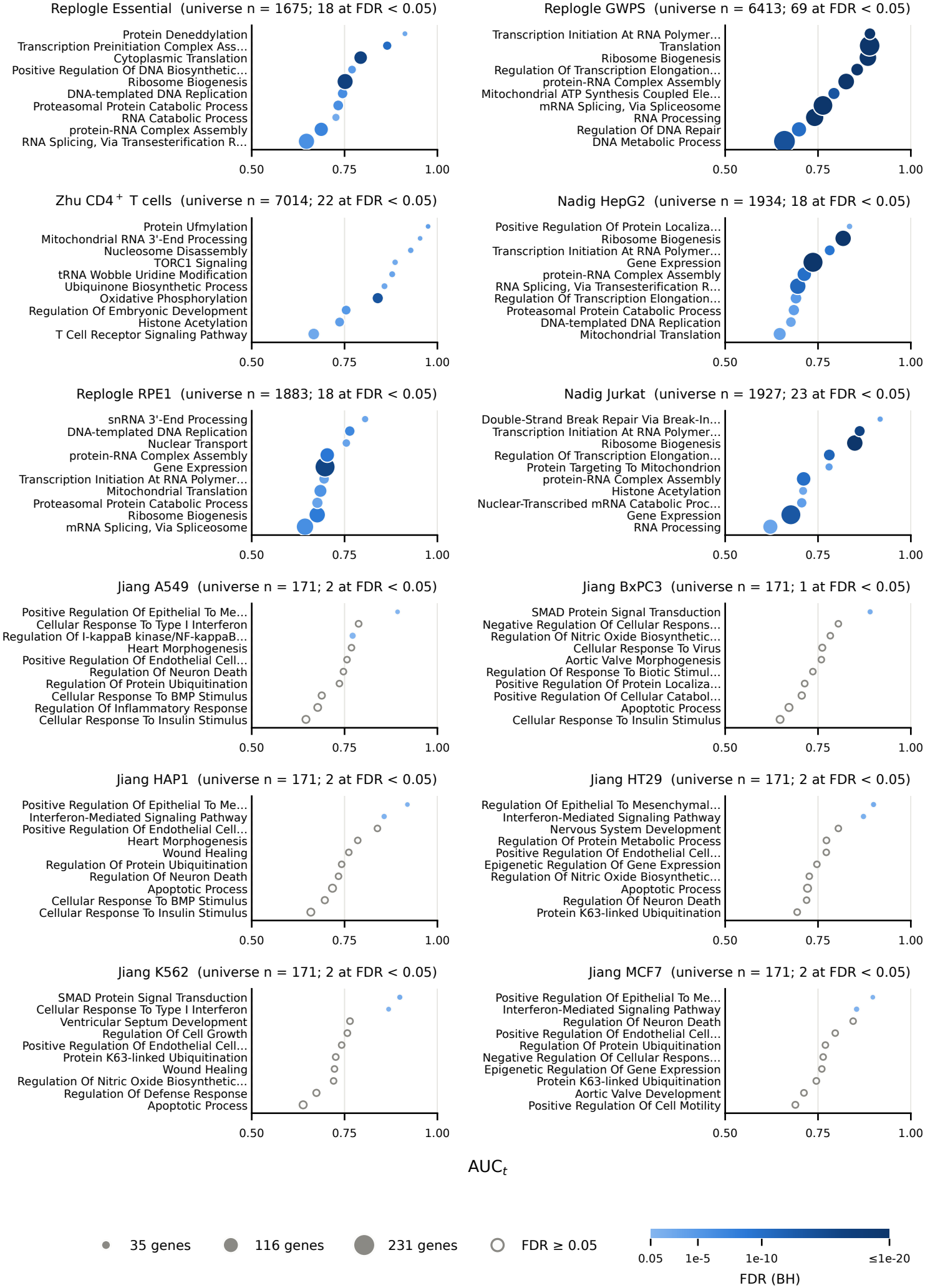
Well-aligned perturbations share biological processes. GO biological-process terms whose members are more aligned than the screen’s other perturbed genes: one-sided Mann–Whitney test of the members’ AUC_ln *K*_, Benjamini–Hochberg FDR over every term. To show different processes, a term is left out when a term of lower FDR falls in the same category of the generic GO slim (its most specific slim ancestor), or shares half or more of its genes. The ten remaining terms of lowest FDR are shown in order of their AUC_*t*_ (Methods § 8.4) sized by the term’s members, colored by the test’s FDR and hollow at FDR ≥ 0.05. Each title gives the number of perturbed genes with at least one GO biological-process annotation and the number of remaining terms at FDR *<* 0.05. Norman is not shown here as no processes reach significance.

**Figure S5:**
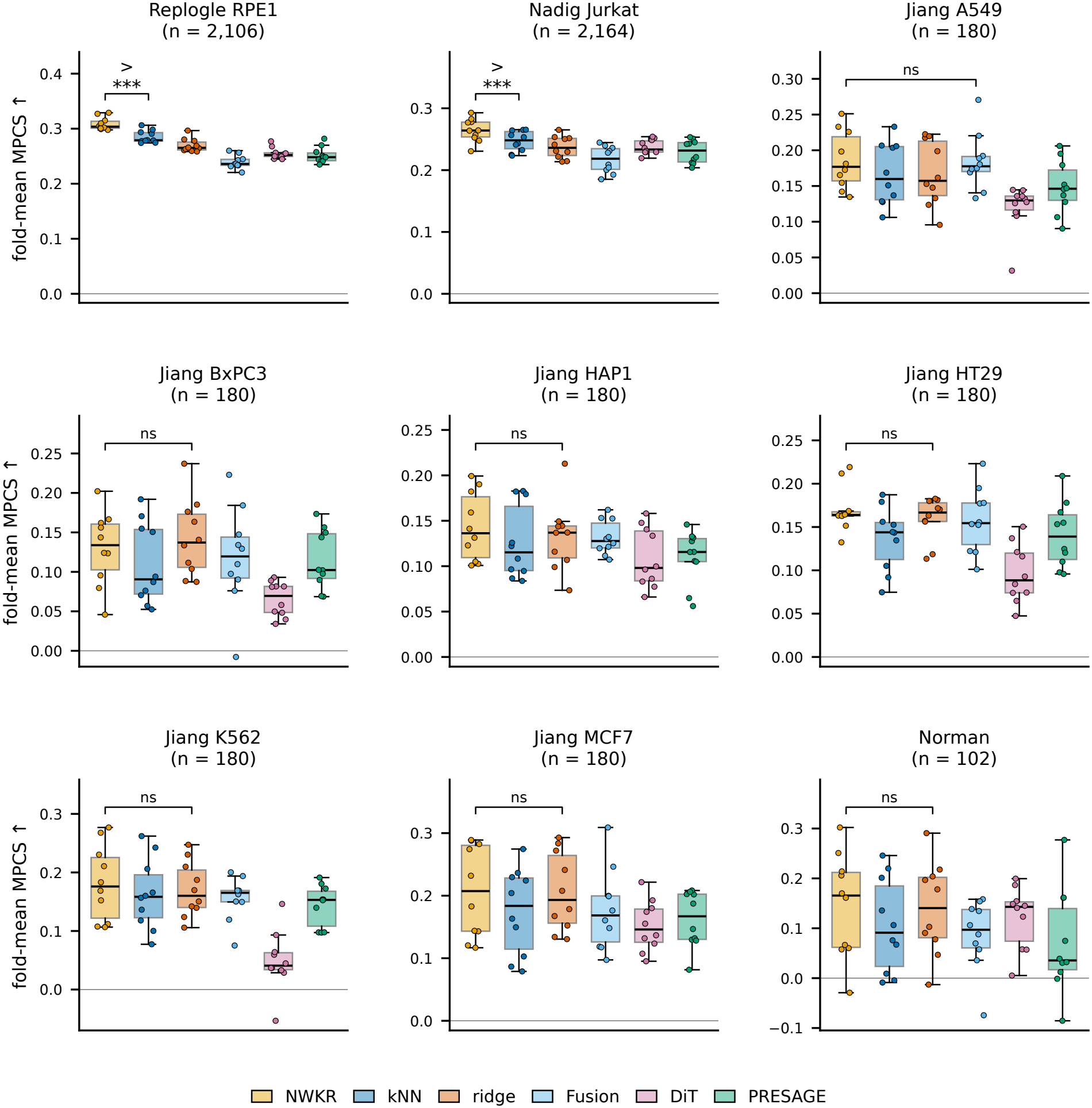
The NWKR matches or beats the next-best model in the remaining screens. As in Figure 5, for the screens of Figure S1; each bracket tests whether the NWKR’s mean score differs from the next-best model’s. It is significantly higher on Replogle RPE1 and Nadig Jurkat. On the other 7 screens the difference is not significant.

**Figure S6:**
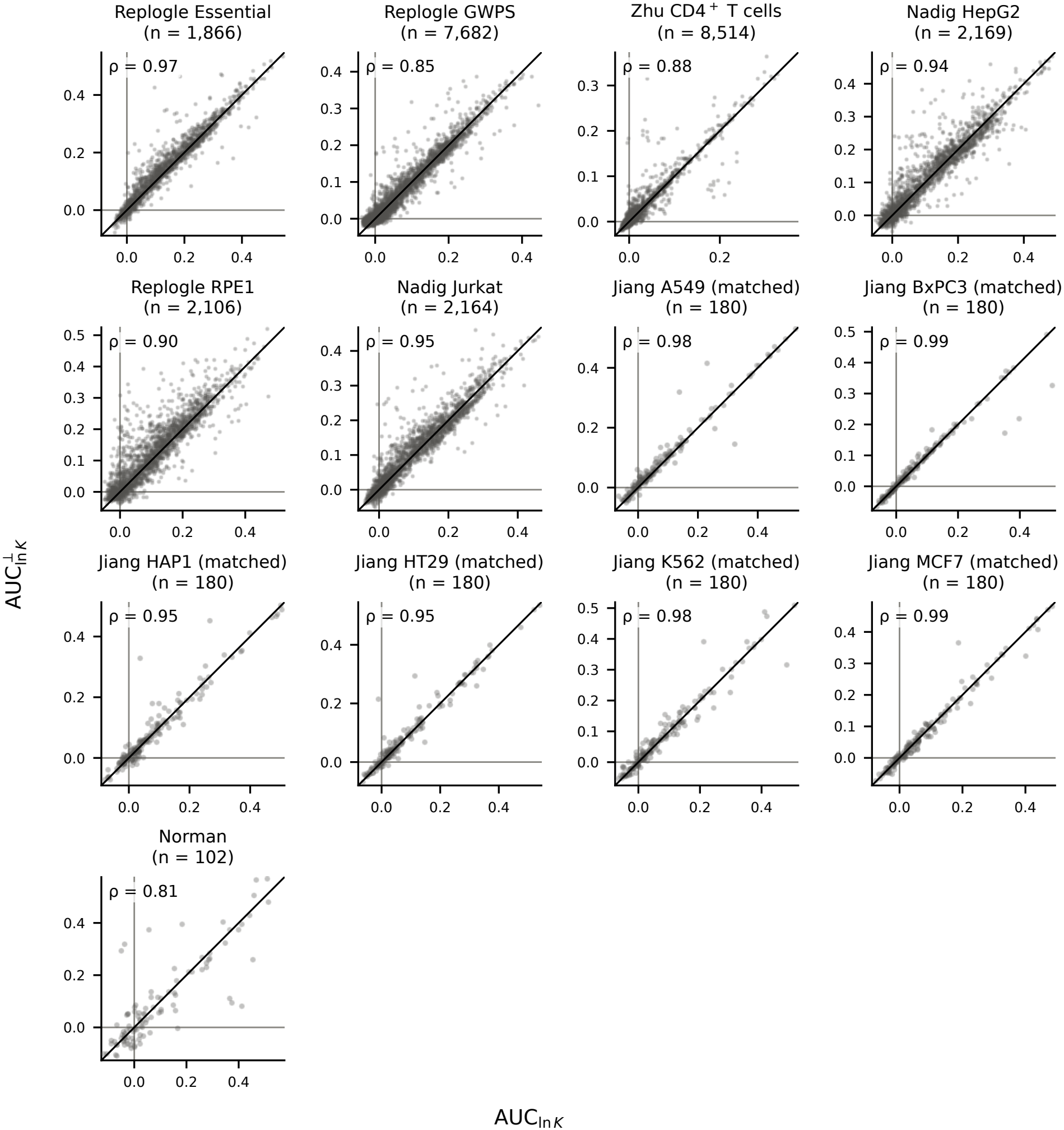
Projected alignment and alignment agree. On all screens, a perturbation’s alignment is correlated to its alignment following the projection of the mean.

**Figure S7:**
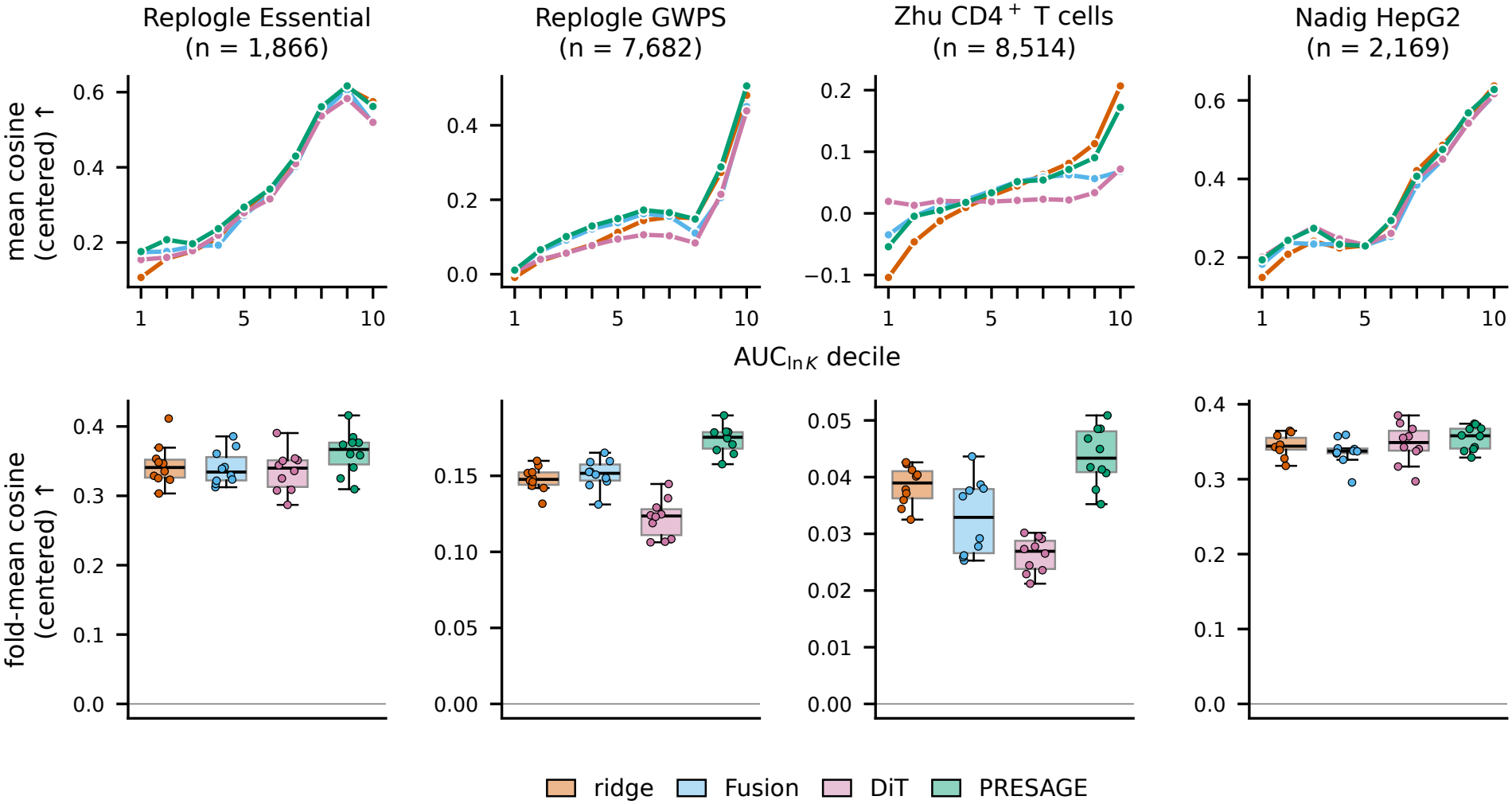
Centered cosine can inflate model performance on low-alignment perturbations. As Figure 2, with the centered cosine in place of the projected cosine (MPCS): the training perturbations’ mean response is subtracted from prediction and truth. Top: the average centered cosine of each alignment (AUC_ln *K*_) decile’s held-out perturbations, for ridge, Fusion, DiT and PRESAGE. Bottom: each point is the average centered cosine over the perturbations of one of the ten cross-validation folds.

**Figure S8:**
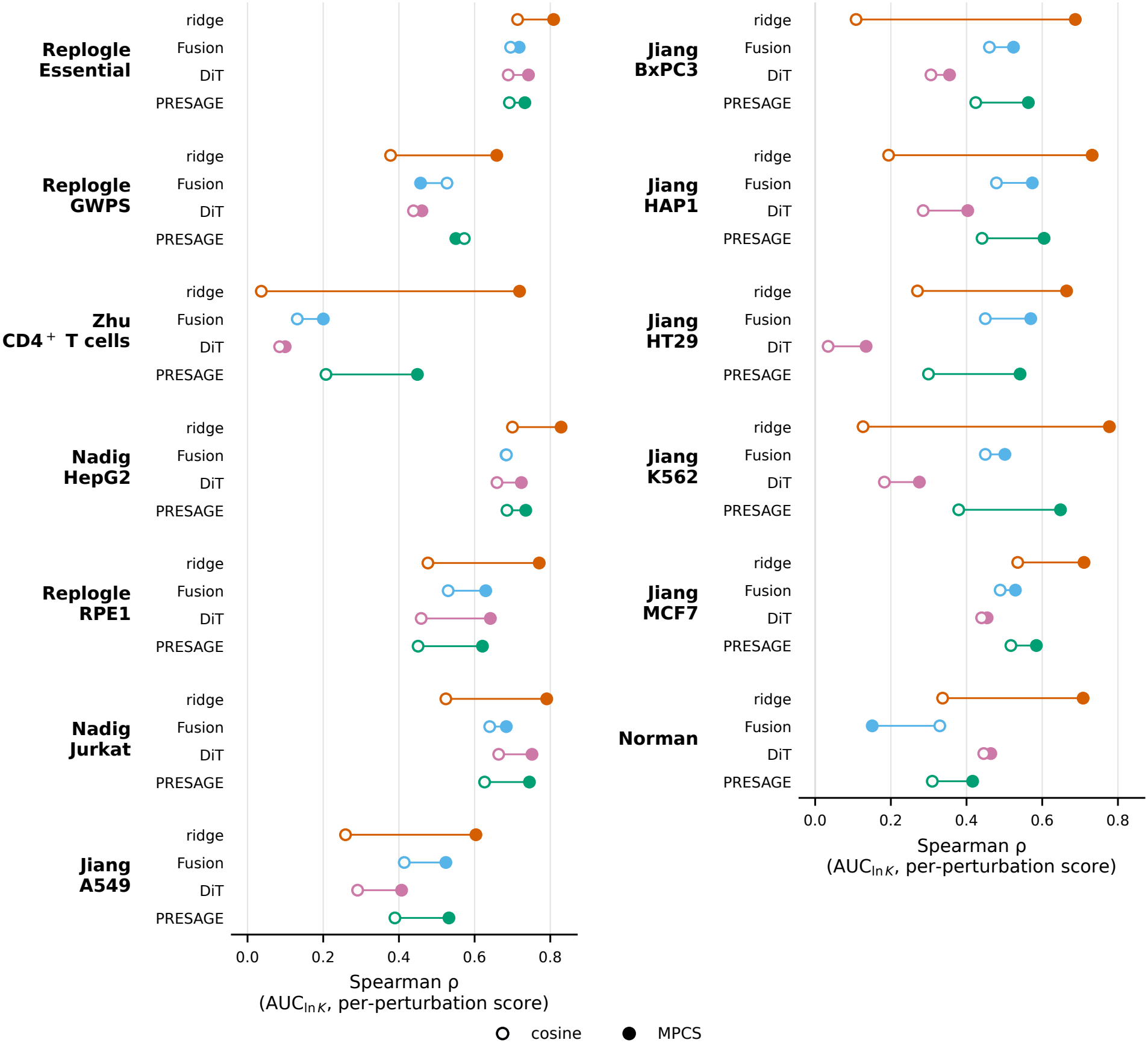
The mean response weakens the link between performance and alignment. Each row is one model on one screen; rows are grouped by screen, the four main screens first. The x-axis is the Spearman correlation, across the screen’s perturbations, of alignment (AUC_ln *K*_) with the model’s per-perturbation score. Open circles: the score is the cosine between prediction and truth. Filled circles: the score is the cosine after the training perturbations’ mean direction is projected out of prediction and truth. For Fusion on Nadig HepG2 the two correlations differ by 0.001, so its circles overlap. The mean response is shared by all perturbations, so a prediction near it gets a high cosine whether or not the perturbation is aligned. Projecting it out makes the score track alignment more closely in 48 of the 52 rows. The exceptions are Fusion on Replogle GWPS, Nadig HepG2 and Norman, and PRESAGE on Replogle GWPS.

**Table S1:** Each model’s score per alignment decile. The MPCS of each alignment (AUC_ln *K*_) decile’s held-out perturbations (the values of the top row of Figure 2 and Figure S1), with *ρ* from Table 1. The mean column lists MPCS averaged over all deciles.

|  |  |  |  | alignment decile |  |  |  |  |  |  |  |  |  |
| screen | model | *ρ* | mean | 1 | 2 | 3 | 4 | 5 | 6 | 7 | 8 | 9 | 10 |
|---|---|---|---|---|---|---|---|---|---|---|---|---|---|
| Replogle Essential | ridge | 0.81 | 0.301 | −0.009 | 0.048 | 0.095 | 0.155 | 0.260 | 0.317 | 0.415 | 0.556 | 0.601 | 0.574 |
|  | Fusion | 0.72 | 0.285 | 0.013 | 0.044 | 0.075 | 0.127 | 0.239 | 0.290 | 0.386 | 0.545 | 0.598 | 0.533 |
|  | DiT | 0.74 | 0.285 | −0.003 | 0.042 | 0.083 | 0.148 | 0.237 | 0.296 | 0.398 | 0.543 | 0.572 | 0.534 |
|  | PRESAGE | 0.73 | 0.302 | 0.006 | 0.065 | 0.094 | 0.162 | 0.261 | 0.305 | 0.413 | 0.559 | 0.597 | 0.556 |
| Replogle GWPS | ridge | 0.66 | 0.088 | −0.022 | −0.004 | 0.002 | 0.010 | 0.021 | 0.032 | 0.044 | 0.101 | 0.246 | 0.452 |
|  | Fusion | 0.46 | 0.079 | −0.007 | −0.003 | 0.007 | 0.019 | 0.027 | 0.027 | 0.036 | 0.062 | 0.197 | 0.430 |
|  | DiT | 0.46 | 0.070 | −0.011 | −0.000 | 0.001 | 0.009 | 0.012 | 0.011 | 0.020 | 0.054 | 0.194 | 0.408 |
|  | PRESAGE | 0.55 | 0.096 | −0.014 | −0.000 | 0.013 | 0.024 | 0.031 | 0.038 | 0.042 | 0.091 | 0.259 | 0.474 |
| Zhu CD4<sup>+</sup> T cells | ridge | 0.72 | 0.038 | −0.099 | −0.043 | −0.011 | 0.010 | 0.028 | 0.043 | 0.061 | 0.078 | 0.110 | 0.203 |
|  | Fusion | 0.20 | 0.034 | −0.029 | −0.002 | 0.015 | 0.024 | 0.039 | 0.051 | 0.061 | 0.063 | 0.057 | 0.064 |
|  | DiT | 0.10 | 0.026 | 0.022 | 0.016 | 0.021 | 0.020 | 0.020 | 0.019 | 0.019 | 0.019 | 0.029 | 0.076 |
|  | PRESAGE | 0.45 | 0.045 | −0.055 | −0.004 | 0.007 | 0.019 | 0.037 | 0.053 | 0.056 | 0.072 | 0.092 | 0.173 |
| Nadig HepG2 | ridge | 0.83 | 0.256 | −0.002 | 0.027 | 0.051 | 0.096 | 0.145 | 0.260 | 0.408 | 0.461 | 0.522 | 0.595 |
|  | Fusion | 0.68 | 0.235 | 0.019 | 0.028 | 0.031 | 0.076 | 0.117 | 0.214 | 0.377 | 0.427 | 0.499 | 0.567 |
|  | DiT | 0.72 | 0.243 | 0.008 | 0.023 | 0.043 | 0.085 | 0.123 | 0.234 | 0.402 | 0.445 | 0.497 | 0.573 |
|  | PRESAGE | 0.74 | 0.253 | 0.016 | 0.028 | 0.051 | 0.087 | 0.129 | 0.259 | 0.402 | 0.452 | 0.523 | 0.579 |
| Replogle RPE1 | ridge | 0.77 | 0.270 | 0.024 | 0.036 | 0.097 | 0.143 | 0.241 | 0.288 | 0.392 | 0.454 | 0.480 | 0.540 |
|  | Fusion | 0.63 | 0.240 | 0.041 | 0.045 | 0.068 | 0.100 | 0.192 | 0.247 | 0.343 | 0.424 | 0.433 | 0.502 |
|  | DiT | 0.64 | 0.255 | 0.039 | 0.051 | 0.067 | 0.143 | 0.235 | 0.284 | 0.385 | 0.425 | 0.439 | 0.482 |
|  | PRESAGE | 0.62 | 0.252 | 0.041 | 0.045 | 0.092 | 0.137 | 0.228 | 0.281 | 0.380 | 0.410 | 0.417 | 0.487 |
| Nadig Jurkat | ridge | 0.79 | 0.237 | −0.052 | 0.044 | 0.078 | 0.116 | 0.167 | 0.253 | 0.317 | 0.459 | 0.475 | 0.515 |
|  | Fusion | 0.68 | 0.217 | −0.023 | 0.035 | 0.052 | 0.073 | 0.121 | 0.199 | 0.303 | 0.449 | 0.459 | 0.503 |
|  | DiT | 0.75 | 0.237 | −0.009 | 0.027 | 0.048 | 0.095 | 0.141 | 0.243 | 0.325 | 0.462 | 0.505 | 0.536 |
|  | PRESAGE | 0.74 | 0.230 | −0.033 | 0.022 | 0.058 | 0.097 | 0.134 | 0.242 | 0.316 | 0.461 | 0.481 | 0.521 |
| Jiang A549 | ridge | 0.60 | 0.167 | −0.023 | 0.050 | 0.095 | 0.117 | 0.136 | 0.123 | 0.185 | 0.251 | 0.258 | 0.482 |
|  | Fusion | 0.52 | 0.184 | 0.052 | 0.022 | 0.074 | 0.145 | 0.093 | 0.111 | 0.267 | 0.329 | 0.280 | 0.471 |
|  | DiT | 0.41 | 0.120 | 0.054 | 0.063 | 0.001 | 0.072 | 0.083 | 0.091 | 0.118 | 0.146 | 0.194 | 0.376 |
|  | PRESAGE | 0.53 | 0.149 | −0.003 | 0.015 | 0.098 | 0.085 | 0.112 | 0.135 | 0.137 | 0.290 | 0.210 | 0.407 |
| Jiang BxPC3 | ridge | 0.69 | 0.143 | −0.019 | −0.003 | 0.068 | 0.063 | 0.070 | 0.123 | 0.191 | 0.181 | 0.259 | 0.493 |
|  | Fusion | 0.52 | 0.118 | 0.024 | 0.022 | −0.018 | 0.080 | −0.002 | 0.109 | 0.146 | 0.145 | 0.211 | 0.468 |
|  | DiT | 0.36 | 0.066 | −0.042 | 0.007 | 0.058 | −0.045 | −0.006 | 0.059 | 0.120 | 0.060 | 0.097 | 0.348 |
|  | PRESAGE | 0.56 | 0.115 | −0.015 | 0.010 | 0.068 | 0.041 | 0.076 | 0.121 | 0.120 | 0.100 | 0.216 | 0.416 |
| Jiang HAP1 | ridge | 0.73 | 0.132 | −0.052 | 0.049 | 0.036 | 0.070 | 0.102 | 0.097 | 0.192 | 0.168 | 0.263 | 0.394 |
|  | Fusion | 0.57 | 0.131 | −0.004 | 0.062 | 0.049 | 0.063 | 0.075 | 0.079 | 0.162 | 0.223 | 0.269 | 0.336 |
|  | DiT | 0.40 | 0.109 | −0.001 | 0.069 | 0.091 | 0.052 | 0.110 | 0.052 | 0.101 | 0.086 | 0.218 | 0.311 |
|  | PRESAGE | 0.60 | 0.110 | 0.000 | 0.028 | 0.016 | 0.085 | 0.045 | 0.085 | 0.144 | 0.128 | 0.212 | 0.356 |
| Jiang HT29 | ridge | 0.66 | 0.159 | −0.023 | 0.042 | 0.084 | 0.125 | 0.108 | 0.143 | 0.174 | 0.231 | 0.354 | 0.356 |
|  | Fusion | 0.57 | 0.158 | 0.034 | 0.024 | 0.067 | 0.112 | 0.177 | 0.131 | 0.189 | 0.200 | 0.297 | 0.349 |
|  | DiT | 0.13 | 0.096 | −0.007 | 0.129 | 0.074 | 0.066 | 0.151 | 0.072 | 0.052 | 0.105 | 0.158 | 0.161 |
|  | PRESAGE | 0.54 | 0.141 | −0.022 | 0.059 | 0.086 | 0.120 | 0.103 | 0.132 | 0.137 | 0.182 | 0.302 | 0.312 |
| Jiang K562 | ridge | 0.78 | 0.171 | −0.038 | 0.005 | 0.096 | 0.099 | 0.103 | 0.194 | 0.251 | 0.267 | 0.305 | 0.425 |
|  | Fusion | 0.50 | 0.156 | 0.065 | −0.025 | 0.063 | 0.151 | 0.111 | 0.174 | 0.210 | 0.252 | 0.252 | 0.304 |
|  | DiT | 0.28 | 0.049 | 0.017 | 0.016 | 0.019 | −0.012 | 0.033 | 0.031 | 0.051 | 0.074 | 0.145 | 0.116 |
|  | PRESAGE | 0.65 | 0.144 | −0.011 | 0.000 | 0.067 | 0.078 | 0.084 | 0.205 | 0.201 | 0.203 | 0.259 | 0.349 |
| Jiang MCF7 | ridge | 0.71 | 0.206 | −0.051 | 0.021 | 0.123 | 0.168 | 0.189 | 0.203 | 0.270 | 0.287 | 0.398 | 0.453 |
|  | Fusion | 0.53 | 0.177 | 0.003 | 0.097 | 0.093 | 0.095 | 0.192 | 0.108 | 0.220 | 0.246 | 0.312 | 0.405 |
|  | DiT | 0.45 | 0.152 | 0.055 | 0.035 | 0.015 | 0.070 | 0.201 | 0.138 | 0.179 | 0.203 | 0.259 | 0.362 |
|  | PRESAGE | 0.58 | 0.162 | −0.018 | 0.007 | 0.041 | 0.074 | 0.180 | 0.148 | 0.289 | 0.220 | 0.306 | 0.377 |
| Norman | ridge | 0.71 | 0.140 | −0.070 | −0.055 | −0.027 | −0.063 | 0.124 | 0.094 | 0.252 | 0.366 | 0.353 | 0.415 |
|  | Fusion | 0.15 | 0.087 | 0.004 | 0.090 | 0.116 | −0.022 | 0.088 | −0.010 | 0.126 | 0.245 | 0.216 | 0.034 |
|  | DiT | 0.46 | 0.123 | −0.021 | −0.004 | 0.099 | −0.018 | 0.071 | 0.063 | 0.243 | 0.304 | 0.240 | 0.252 |
|  | PRESAGE | 0.42 | 0.071 | −0.027 | −0.014 | 0.023 | −0.020 | 0.047 | −0.039 | 0.130 | 0.202 | 0.170 | 0.229 |

**Table S2:**
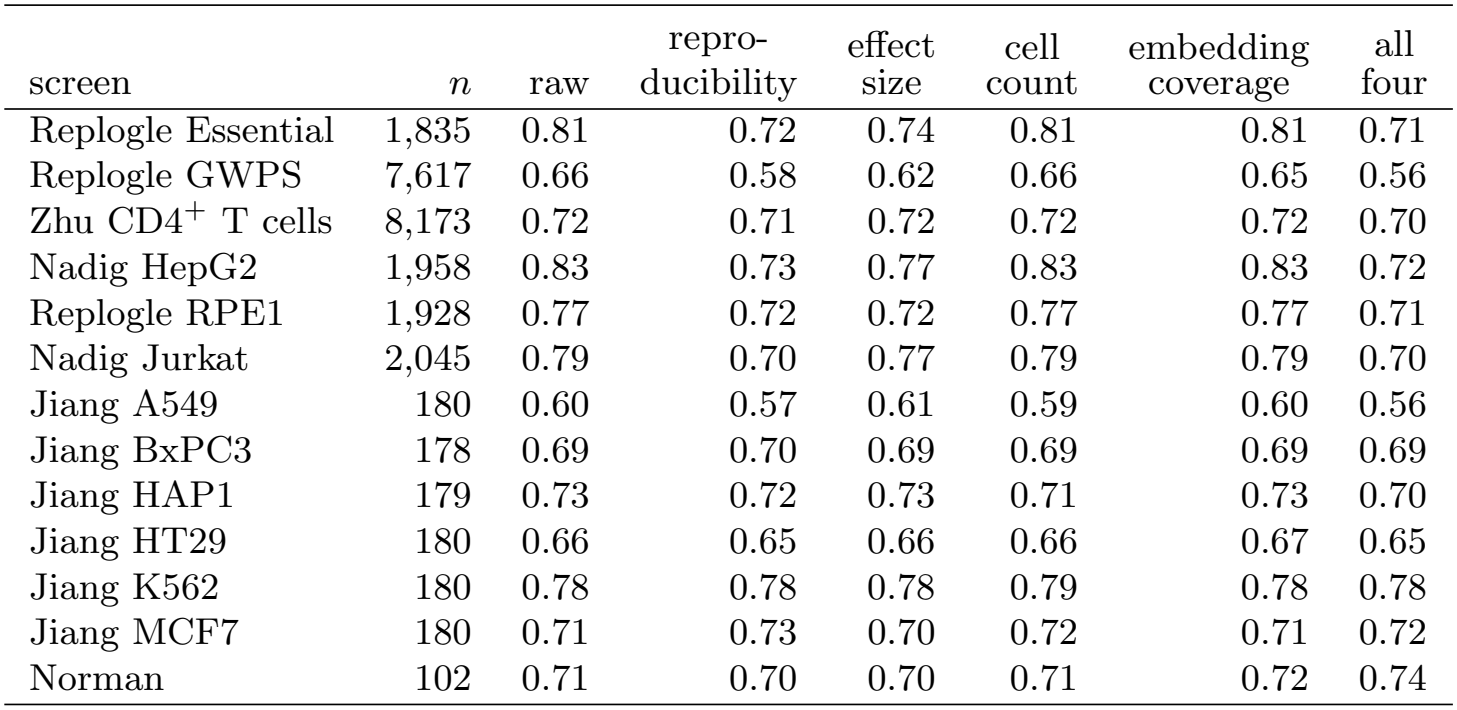
Alignment still tracks ridge’s scores when candidate confounders are controlled for. The Spearman correlation, across a screen’s perturbations, of alignment (AUC_ln *K*_) with ridge’s per-perturbation MPCS: raw, partial given each covariate alone, and partial given all four covariates together. Reproducibility: the full-depth split-half reliability of the perturbation’s response (Spearman–Brown). Effect size: the L2 norm of the response. Cell count: the perturbation’s number of cells. Embedding coverage: the number of the 40 embedding sources that embed the perturbed gene. A partial correlation correlates the residuals of the ranks after a linear fit on the covariates’ ranks. *n*: the perturbations that have every covariate; a column with one covariate uses every perturbation that has it. The Jiang screens are on treatment-matched controls, reproducibility included.

| screen | *n* | raw | repro-ducibility | effect size | cell count | embedding coverage | all four |
|---|---|---|---|---|---|---|---|
| Replogle Essential | 1,835 | 0.81 | 0.72 | 0.74 | 0.81 | 0.81 | 0.71 |
| Replogle GWPS | 7,617 | 0.66 | 0.58 | 0.62 | 0.66 | 0.65 | 0.56 |
| Zhu CD4<sup>+</sup> T cells | 8,173 | 0.72 | 0.71 | 0.72 | 0.72 | 0.72 | 0.70 |
| Nadig HepG2 | 1,958 | 0.83 | 0.73 | 0.77 | 0.83 | 0.83 | 0.72 |
| Replogle RPE1 | 1,928 | 0.77 | 0.72 | 0.72 | 0.77 | 0.77 | 0.71 |
| Nadig Jurkat | 2,045 | 0.79 | 0.70 | 0.77 | 0.79 | 0.79 | 0.70 |
| Jiang A549 | 180 | 0.60 | 0.57 | 0.61 | 0.59 | 0.60 | 0.56 |
| Jiang BxPC3 | 178 | 0.69 | 0.70 | 0.69 | 0.69 | 0.69 | 0.69 |
| Jiang HAP1 | 179 | 0.73 | 0.72 | 0.73 | 0.71 | 0.73 | 0.70 |
| Jiang HT29 | 180 | 0.66 | 0.65 | 0.66 | 0.66 | 0.67 | 0.65 |
| Jiang K562 | 180 | 0.78 | 0.78 | 0.78 | 0.79 | 0.78 | 0.78 |
| Jiang MCF7 | 180 | 0.71 | 0.73 | 0.70 | 0.72 | 0.71 | 0.72 |
| Norman | 102 | 0.71 | 0.70 | 0.70 | 0.71 | 0.72 | 0.74 |

**Table S3:** Alignment still tracks Fusion’s scores when candidate confounders are controlled for. Same as Table S2, for Fusion.

| screen | *n* | raw | repro-ducibility | effect size | cell count | embedding coverage | all four |
|---|---|---|---|---|---|---|---|
| Replogle Essential | 1,835 | 0.72 | 0.57 | 0.63 | 0.72 | 0.72 | 0.57 |
| Replogle GWPS | 7,617 | 0.46 | 0.38 | 0.42 | 0.45 | 0.45 | 0.36 |
| Zhu CD4<sup>+</sup> T cells | 8,173 | 0.20 | 0.18 | 0.21 | 0.21 | 0.20 | 0.20 |
| Nadig HepG2 | 1,958 | 0.68 | 0.52 | 0.58 | 0.68 | 0.68 | 0.50 |
| Replogle RPE1 | 1,928 | 0.63 | 0.55 | 0.56 | 0.62 | 0.63 | 0.53 |
| Nadig Jurkat | 2,045 | 0.68 | 0.57 | 0.65 | 0.68 | 0.68 | 0.56 |
| Jiang A549 | 180 | 0.52 | 0.48 | 0.53 | 0.49 | 0.51 | 0.45 |
| Jiang BxPC3 | 178 | 0.52 | 0.53 | 0.53 | 0.53 | 0.52 | 0.53 |
| Jiang HAP1 | 179 | 0.57 | 0.55 | 0.57 | 0.53 | 0.58 | 0.54 |
| Jiang HT29 | 180 | 0.57 | 0.55 | 0.57 | 0.56 | 0.58 | 0.56 |
| Jiang K562 | 180 | 0.50 | 0.50 | 0.52 | 0.50 | 0.50 | 0.51 |
| Jiang MCF7 | 180 | 0.53 | 0.54 | 0.53 | 0.55 | 0.53 | 0.55 |
| Norman | 102 | 0.15 | 0.13 | 0.14 | 0.15 | 0.15 | 0.15 |

**Table S4:** Alignment still tracks DiT’s scores when candidate confounders are controlled for. Same as Table S2, for DiT.

| screen | *n* | raw | repro-ducibility | effect size | cell count | embedding coverage | all four |
|---|---|---|---|---|---|---|---|
| Replogle Essential | 1,835 | 0.74 | 0.61 | 0.65 | 0.75 | 0.74 | 0.60 |
| Replogle GWPS | 7,617 | 0.46 | 0.37 | 0.42 | 0.46 | 0.46 | 0.35 |
| Zhu CD4<sup>+</sup> T cells | 8,173 | 0.10 | 0.08 | 0.08 | 0.09 | 0.10 | 0.07 |
| Nadig HepG2 | 1,958 | 0.72 | 0.56 | 0.63 | 0.72 | 0.72 | 0.55 |
| Replogle RPE1 | 1,928 | 0.64 | 0.54 | 0.56 | 0.63 | 0.64 | 0.53 |
| Nadig Jurkat | 2,045 | 0.75 | 0.66 | 0.72 | 0.75 | 0.75 | 0.65 |
| Jiang A549 | 180 | 0.41 | 0.35 | 0.41 | 0.37 | 0.40 | 0.33 |
| Jiang BxPC3 | 178 | 0.36 | 0.39 | 0.35 | 0.36 | 0.36 | 0.38 |
| Jiang HAP1 | 179 | 0.40 | 0.34 | 0.39 | 0.34 | 0.39 | 0.30 |
| Jiang HT29 | 180 | 0.13 | 0.07 | 0.13 | 0.11 | 0.15 | 0.07 |
| Jiang K562 | 180 | 0.28 | 0.27 | 0.30 | 0.27 | 0.27 | 0.28 |
| Jiang MCF7 | 180 | 0.45 | 0.46 | 0.44 | 0.46 | 0.46 | 0.46 |
| Norman | 102 | 0.46 | 0.44 | 0.45 | 0.46 | 0.48 | 0.46 |

**Table S5:** Alignment still tracks PRESAGE’s scores when candidate confounders are controlled for. Same as Table S2, for PRESAGE.

| screen | *n* | raw | repro-ducibility | effect size | cell count | embedding coverage | all four |
|---|---|---|---|---|---|---|---|
| Replogle Essential | 1,835 | 0.73 | 0.59 | 0.64 | 0.74 | 0.73 | 0.58 |
| Replogle GWPS | 7,617 | 0.55 | 0.45 | 0.51 | 0.55 | 0.55 | 0.44 |
| Zhu CD4<sup>+</sup> T cells | 8,173 | 0.45 | 0.42 | 0.45 | 0.45 | 0.45 | 0.42 |
| Nadig HepG2 | 1,958 | 0.74 | 0.58 | 0.64 | 0.73 | 0.74 | 0.57 |
| Replogle RPE1 | 1,928 | 0.62 | 0.52 | 0.53 | 0.61 | 0.62 | 0.50 |
| Nadig Jurkat | 2,045 | 0.74 | 0.64 | 0.71 | 0.74 | 0.74 | 0.64 |
| Jiang A549 | 180 | 0.53 | 0.49 | 0.53 | 0.51 | 0.53 | 0.48 |
| Jiang BxPC3 | 178 | 0.56 | 0.57 | 0.56 | 0.56 | 0.57 | 0.56 |
| Jiang HAP1 | 179 | 0.60 | 0.60 | 0.60 | 0.58 | 0.60 | 0.57 |
| Jiang HT29 | 180 | 0.54 | 0.52 | 0.54 | 0.53 | 0.57 | 0.53 |
| Jiang K562 | 180 | 0.65 | 0.65 | 0.65 | 0.65 | 0.65 | 0.65 |
| Jiang MCF7 | 180 | 0.58 | 0.59 | 0.57 | 0.58 | 0.59 | 0.58 |
| Norman | 102 | 0.42 | 0.41 | 0.40 | 0.42 | 0.42 | 0.42 |

**Table S6:**
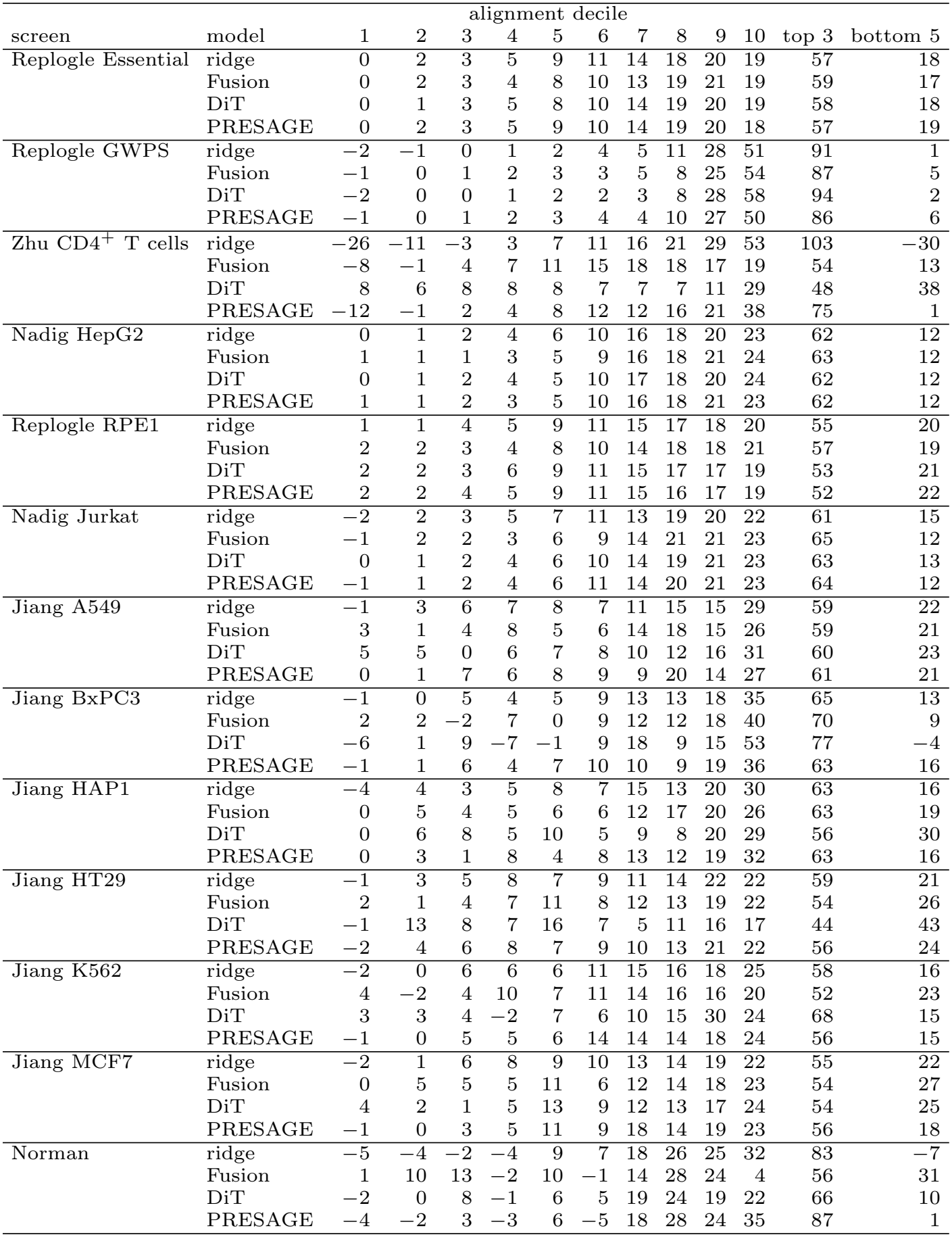
Each alignment decile’s share of a model’s score. Per screen and model, the share (%) of the model’s summed per-perturbation MPCS carried by the held-out perturbations of each alignment (AUC_ln *K*_) decile, and by the top three and bottom five deciles together. Deciles as in Table S1.

**Table S7:**
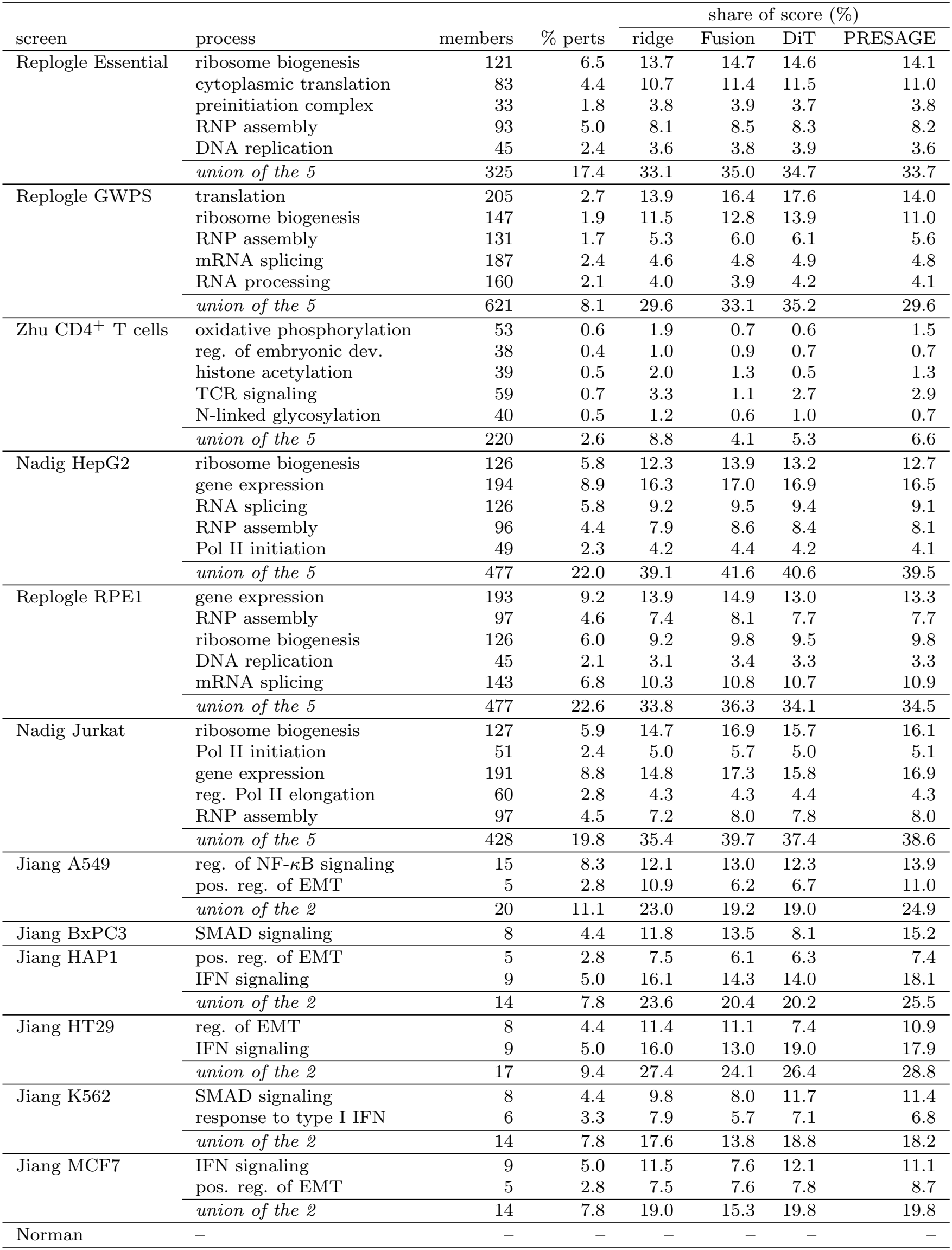
The share of each model’s score carried by the perturbations of GO processes. For each screen, the processes are the tick rows of Figure 3 and Figure S3. The process column names the GO biological process. The members column reports the numbers of perturbations whose perturbed gene is a member of the process in that row. The % perts column reports their share of the screen’s perturbations. The model columns display the share of the model’s summed per-perturbation MPCS.

## References

[1] J. M. Replogle, R. A. Saunders, A. N. Pogson, J. A. Hussmann, A. Lenail, A. Guna, L. Mascibroda, E. J. Wagner, K. Adelman, G. Lithwick-Yanai, N. Iremadze, F. Oberstrass, D. Lipson, J. L. Bonnar, M. Jost, T. M. Norman, and J. S. Weissman. Mapping information-rich genotype-phenotype landscapes with genome-scale Perturb-seq. Cell, 185(14):2559–2575.e28, 2022.

[2] R. Zhu, E. Dann, J. Yan, J. Reyes Retana, R. Goto, R. C. Guitche, L. Brixi, M. Ota, A. Hartman, T. L. Roth, A. T. Satpathy, J. K. Pritchard, and A. Marson. Genome-scale perturb-seq in primary human CD4+ T cells maps context-specific regulators of T cell programs and human immune traits. Cell, 189(22):6988–7012.e17, 2026.

[3] A. C. Huang, T.-S. Hsieh, J. Zhu, J. Michuda, A. Teng, S. Kim, E. M. Rumsey, S. K. Lam, I. Anigbogu, P. Wright, M. Ameen, K. You, C. J. Graves, H. J. Kim, A. J. Litterman, R. V. Sit, A. Blocker, and C. Chu. X-Atlas/Orion: Genome-wide Perturb-seq datasets via a scalable fix-cryopreserve platform for training dose-dependent biological foundation models. bioRxiv, 2025. Preprint.

[4] A. Bradu, J. D. Blair, E. M. Cumming, I. N. Grabski, I. Mascio, J. Lee, C. McCormick, R. Rathi, B. Nalbant, C. Dong, C. A. Lareau, and R. Satija. Genome-wide single-cell perturbation screens with VIPerturb-seq. bioRxiv, 2026. Preprint.

[5] Y. Roohani, K. Huang, and J. Leskovec. Predicting transcriptional outcomes of novel multigene perturbations with GEARS. Nature Biotechnology, 42:927–935, 2024.

[6] H. Cui, C. Wang, H. Maan, K. Pang, F. Luo, N. Duan, and B. Wang. scGPT: toward building a foundation model for single-cell multi-omics using generative AI. Nature Methods, 21:1470–1480, 2024.

[7] C. Ahlmann-Eltze, W. Huber, and S. Anders. Deep-learning-based gene perturbation effect prediction does not yet outperform simple linear baselines. Nature Methods, 22(8):1657–1661, 2025.

[8] R. Viñas Torné, M. Wiatrak, Z. Piran, S. Fan, L. Jiang, S. A. Teichmann, M. Nitzan, and M. Brbić. Systema: a framework for evaluating genetic perturbation response prediction beyond systematic variation. Nature Biotechnology, 44(6):1050–1059, 2026.

[9] H. E. Miller, G. M. Mejia, F. J. A. Leblanc, B. Swain, B. Wang, and L. P. De Lima Camillo. Deep learning perturbation models can outperform baselines on calibrated metrics. Nature Biotechnology, 2026.

[10] G. M. Mejia, H. E. Miller, F. J. A. Leblanc, B. Wang, B. Swain, and L. P. De Lima Camillo. Needles in the haystack: Addressing signal dilution improves scRNA-seq perturbation response modeling and evaluation. In Proceedings of the 43rd International Conference on Machine Learning, volume 306 of Proceedings of Machine Learning Research, pages 87494–87511. PMLR, 2026.

[11] R. Littman, J. Levine, S. Maleki, Y. Lee, V. Ermakov, L. Qiu, A. Wu, K. Huang, R. Lopez, G. Scalia, T. Biancalani, D. Richmond, A. Regev, and J.-C. Hütter. Gene-embedding-based prediction and functional evaluation of perturbation expression responses with PRESAGE. bioRxiv, 2025. Preprint.

[12] E. Cole, G.-J. Huizing, S. Addagudi, N. Ho, E. Hasanaj, M. Kuijs, T. Johnstone, M. Carilli, A. Davi, C. Ellington, C. Feinauer, P. Li, R. Menegaux, S. Mohammadi, Y. Shao, J. Zhang, E. Lundberg, L. Song, Z. Bar-Joseph, and E. P. Xing. Foundation models improve perturbation response prediction. bioRxiv, 2026. Preprint.

[13] M. Ashburner, C. A. Ball, J. A. Blake, D. Botstein, H. Butler, J. M. Cherry, A. P. Davis, K. Dolinski, S. S. Dwight, J. T. Eppig, M. A. Harris, D. P. Hill, L. Issel-Tarver, A. Kasarskis, S. Lewis, J. C. Matese, J. E. Richardson, M. Ringwald, G. M. Rubin, and G. Sherlock. Gene ontology: Tool for the unification of biology. Nature Genetics, 25(1):25–29, 2000.

[14] A. Liberzon, C. Birger, H. Thorvaldsdóttir, M. Ghandi, J. P. Mesirov, and P. Tamayo. The Molecular Signatures Database (MSigDB) hallmark gene set collection. Cell Systems, 1(6):417–425, 2015.

[15] D. Szklarczyk, R. Kirsch, M. Koutrouli, K. Nastou, F. Mehryary, R. Hachilif, A. L. Gable, T. Fang, N. T. Doncheva, S. Pyysalo, P. Bork, L. J. Jensen, and C. von Mering. The STRING database in 2023: protein–protein association networks and functional enrichment analyses for any sequenced genome of interest. Nucleic Acids Research, 51(D1):D638–D646, 2023.

[16] A. Tsherniak, F. Vazquez, P. G. Montgomery, B. A. Weir, G. Kryukov, G. S. Cowley, S. Gill, W. F. Harrington, S. Pantel, J. M. Krill-Burger, R. M. Meyers, L. Ali, A. Goodale, Y. Lee, G. Jiang, J. Hsiao, W. F. J. Gerath, S. Howell, E. Merkel, M. Ghandi, L. A. Garraway, D. E. Root, T. R. Golub, J. S. Boehm, and W. C. Hahn. Defining a cancer dependency map. Cell, 170(3):564–576.e16, 2017.

[17] J. A. Lee and M. Verleysen. Quality assessment of dimensionality reduction: Rank-based criteria. Neurocomputing, 72(7–9):1431–1443, 2009.

[18] J. A. Lee, D. H. Peluffo-Ordóñez, and M. Verleysen. Multi-scale similarities in stochastic neighbour embedding: Reducing dimensionality while preserving both local and global structure. Neurocomputing, 169:246–261, 2015.

[19] E. A. Nadaraya. On estimating regression. Theory of Probability & Its Applications, 9(1):141–142, 1964.

[20] G. S. Watson. Smooth regression analysis. Sankhyā: The Indian Journal of Statistics, Series A, 26(4):359–372, 1964.

[21] A. Nadig, J. M. Replogle, A. N. Pogson, M. Murthy, S. A. McCarroll, J. S. Weissman, E. B. Robinson, and L. J. O’Connor. Transcriptome-wide analysis of differential expression in perturbation atlases. Nature Genetics, 57(5):1228–1237, 2025.

[22] W. Peebles and S. Xie. Scalable diffusion models with transformers. In Proceedings of the IEEE/CVF International Conference on Computer Vision (ICCV), pages 4195–4205, 2023.

[23] L. Funk, K.-C. Su, J. Ly, D. Feldman, A. Singh, B. Moodie, P. C. Blainey, and I. M. Cheeseman. The phenotypic landscape of essential human genes. Cell, 185(24):4634–4653, 2022.

[24] M. Ramezani, E. Weisbart, J. Bauman, A. Singh, J. Yong, M. Lozada, G. P. Way, S. L. Kavari, C. Diaz, E. Leardini, G. Jetley, J. Pagnotta, M. Haghighi, T. M. Batista, J. Pérez-Schindler, M. Claussnitzer, S. Singh, B. A. Cimini, P. C. Blainey, A. E. Carpenter, C. H. Jan, and J. T. Neal. A genome-wide atlas of human cell morphology. Nature Methods, 22(3):621–633, 2025.

[25] Y. Chen and J. Zou. Simple and effective embedding model for single-cell biology built from ChatGPT. Nature Biomedical Engineering, 2025.

[26] R. Luo, L. Sun, Y. Xia, T. Qin, S. Zhang, H. Poon, and T.-Y. Liu. BioGPT: generative pre-trained transformer for biomedical text generation and mining. Briefings in Bioinformatics, 23(6):bbac409, 2022.

[27] Z. Lin, H. Akin, R. Rao, B. Hie, Z. Zhu, W. Lu, N. Smetanin, R. Verkuil, O. Kabeli, Y. Shmueli, A. dos Santos Costa, M. Fazel-Zarandi, T. Sercu, S. Candido, and A. Rives. Evolutionary-scale prediction of atomic-level protein structure with a language model. Science, 379(6637):1123–1130, 2023.

[28] M. Vollenweider and P. Bühlmann. Signal, bounds, and baselines: Principles for evaluating virtual cell perturbation models. bioRxiv, 2026. Preprint.

[29] Y. Wu, E. Wershof, S. M. Schmon, M. Nassar, B. Osinśki, R. Eksi, Z. Yan, R. Stark, K. Zhang, and T. Graepel. PerturBench: Benchmarking machine learning models for cellular perturbation analysis. In Advances in Neural Information Processing Systems 38 (NeurIPS 2025), Datasets and Benchmarks Track, pages 106937–106977, 2025.

[30] The Gene Ontology Consortium, S. A. Aleksander, J. Balhoff, et al. The Gene Ontology knowledgebase in 2023. Genetics, 224(1):iyad031, 2023.

[31] H. B. Mann and D. R. Whitney. On a test of whether one of two random variables is stochastically larger than the other. The Annals of Mathematical Statistics, 18(1):50–60, 1947.

[32] L. Jiang, C. Dalgarno, E. Papalexi, I. Mascio, H.-H. Wessels, H. Yun, N. Iremadze, G. Lithwick-Yanai, D. Lipson, and R. Satija. Systematic reconstruction of molecular pathway signatures using scalable single-cell perturbation screens. Nature Cell Biology, 27(3):505–517, 2025.

[33] J. Fawkes, L. Hodgson, and J. Hartford. Knowledge graphs and reasoning LLMs for finding simple yet effective transcriptomic perturbation predictors, 2026. 2606.08816. Preprint.

[34] A. Vaswani, N. Shazeer, N. Parmar, J. Uszkoreit, L. Jones, A. N. Gomez, L. Kaiser, and I. Polosukhin. Attention is all you need. In Advances in Neural Information Processing Systems, volume 30, 2017.

[35] A. Kalygina, A. Theus, M. Esteban-Medina, and V. Boeva. Where simple baselines fail: Mapping the modeling frontier of perturbation prediction. In ICML 2026 Workshop on Generative and Agentic AI for Biology, 2026.

[36] C. Wang, M. Karimzadeh, N. G. Ravindra, L. R. Bounds, N. Alerasool, A. C. Huang, S. Ma, D. R. Gulbranson, H. Cui, Y. Lee, A. Arjavalingam, E. J. MacKrell, M. S. Wilken, J. Chen, B. W. Herken, J. A. Weber, M. M. Onesto, B. Gonzalez-Teran, N. F. Leung, S. Y. Shi, B. J. Smith, S. K. Lam, A. Barner, P. Wright, E. M. Rumsey, S. Kim, R. V. Sit, A. J. Litterman, C. Chu, and B. Wang. X-Cell: Scaling causal perturbation prediction across diverse cellular contexts via diffusion language models. bioRxiv, 2026. Preprint.

[37] Z. Zhang, Y. Huang, F. Feng, and J. Liu. A low-rank decoder bottleneck bounds reliability in foundation-model perturbation prediction. In Advances in Neural Information Processing Systems, 2026.

[38] T. M. Norman, M. A. Horlbeck, J. M. Replogle, A. Y. Ge, A. Xu, M. Jost, L. A. Gilbert, and J. S. Weissman. Exploring genetic interaction manifolds constructed from rich single-cell phenotypes. Science, 365(6455):786–793, 2019.

[39] T. Stuart, A. Butler, P. Hoffman, C. Hafemeister, E. Papalexi, W. M. Mauck, Y. Hao, M. Stoeckius, P. Smibert, and R. Satija. Comprehensive integration of single-cell data. Cell, 177(7):1888–1902, 2019.

[40] F. A. Wolf, P. Angerer, and F. J. Theis. SCANPY: large-scale single-cell gene expression data analysis. Genome Biology, 19:15, 2018.

[41] M. I. Love, W. Huber, and S. Anders. Moderated estimation of fold change and dispersion for RNA-seq data with DESeq2. Genome Biology, 15:550, 2014.

[42] B. Muzellec, M. Telenćzuk, V. Cabeli, and M. Andreux. PyDESeq2: a python package for bulk RNA-seq differential expression analysis. Bioinformatics, 39(9):btad547, 2023.

[43] J. A. Lee, E. Renard, G. Bernard, P. Dupont, and M. Verleysen. Type 1 and 2 mixtures of Kullback–Leibler divergences as cost functions in dimensionality reduction based on similarity preservation. Neurocomputing, 112:92–108, 2013.

[44] P. Virtanen, R. Gommers, T. E. Oliphant, …, and SciPy 1.0 Contributors. SciPy 1.0: Fundamental algorithms for scientific computing in Python. Nature Methods, 17(3):261–272, 2020.

[45] C. Spearman. Correlation calculated from faulty data. British Journal of Psychology, 3(3):271–295, 1910.

[46] W. Brown. Some experimental results in the correlation of mental abilities. British Journal of Psychology, 3(3):296–322, 1910.

[47] E. Y. Chen, C. M. Tan, Y. Kou, Q. Duan, Z. Wang, G. V. Meirelles, N. R. Clark, and A. Ma’ayan. Enrichr: Interactive and collaborative HTML5 gene list enrichment analysis tool. BMC Bioinformatics, 14:128, 2013.

[48] M. V. Kuleshov, M. R. Jones, A. D. Rouillard, N. F. Fernandez, Q. Duan, Z. Wang, S. Koplev, S. L. Jenkins, K. M. Jagodnik, A. Lachmann, M. G. McDermott, C. D. Monteiro, G. W. Gundersen, and A. Ma’ayan. Enrichr: A comprehensive gene set enrichment analysis web server 2016 update. Nucleic Acids Research, 44(W1):W90–W97, 2016.

[49] Y. Benjamini and Y. Hochberg. Controlling the false discovery rate: A practical and powerful approach to multiple testing. Journal of the Royal Statistical Society: Series B (Methodological), 57(1):289–300, 1995.

[50] J. Kalfon, J. Samaran, G. Peyré, and L. Cantini. scPRINT: pre-training on 50 million cells allows robust gene network predictions. Nature Communications, 16:3607, 2025.

[51] C. V. Theodoris, L. Xiao, A. Chopra, M. D. Chaffin, Z. R. Al Sayed, M. C. Hill, H. Mantineo, E. M. Brydon, Z. Zeng, X. S. Liu, and P. T. Ellinor. Transfer learning enables predictions in network biology. Nature, 618:616–624, 2023.

[52] J. D. Pearce, S. E. Simmonds, G. Mahmoudabadi, L. Krishnan, G. Palla, A.-M. Istrate, A. Tarashansky, B. Nelson, O. Valenzuela, D. Li, S. R. Quake, and T. Karaletsos. TranscriptFormer: A generative cell atlas across 1.5 billion years of evolution. Science, 393(6806):eaec8514, 2026.

[53] S. Peidli, T. D. Green, C. Shen, T. Gross, J. Min, S. Garda, B. Yuan, L. J. Schumacher, J. P. TaylorKing, D. S. Marks, A. Luna, N. Blüthgen, and C. Sander. scPerturb: harmonized single-cell perturbation data. Nature Methods, 21(3):531–540, 2024.

